# Searching a Billion Molecules for a Dollar per Thousand Queries: BitBIRCH Clusters as a Similarity Search Index

**DOI:** 10.64898/2026.12.08.772400

**Authors:** Miroslav Lžičař, Akash Surendran, Ignacio Pickering, Ramón Alain Miranda-Quintana

**Affiliations:** Deep MedChem a.s., Revoluční 764/17, Prague 1 – Old Town, Czechia; Department of Chemistry and Quantum Theory Project, University of Florida, Gainesville, Florida 32611, United States; Department of Chemistry, University of California, Berkeley, California 94720, United States; Bakar Institute of Digital Materials for the Planet, College of Computing, Data Science, and Society, University of California, Berkeley, California 94720, United States

## Abstract

Similarity searching is a fundamental task in cheminformatics, but the growing size of make-on-demand compound collections makes this an increasingly taxing problem. Just the storage of one billion 2048-bit fingerprints alone requires substantial memory, making exhaustive searches computationally expensive. Here, we present an approach that repurposes existing BitBIRCH clusters as an inverted-file index, leveraging the efficiency of a clustering algorithm proven to perform on multi-billion libraries. Clusters are split and merged into approximately 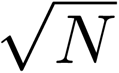 balanced search lists. Then, a routing procedure ranks these lists, restricting exact similarity comparisons only to the most promising candidates. The approach is implemented in the open-source bblean package, which provides three routing strategies. On a library of one billion Enamine REAL molecules, the default router achieved 95% nearest-neighbor recall while substantially reducing search time relative to exhaustive search, with the representative-scoring showing sublinear scaling across multiple datasets.

## 1 Introduction

The similarity principle, “similar molecules have similar properties”, is at the core of medicinal chemistry and cheminformatics. ^1,2^ One of its most direct applications is similarity searching, that is, given a molecule of interest (e.g., a hit from a screening campaign), finding the compounds in a library that are closest to it.^3,4^ This is usually done by representing the molecules with binary fingerprints,^5^ and comparing them with the Tanimoto index,^6,7^ which for two molecules *A* and *B* is calculated as:

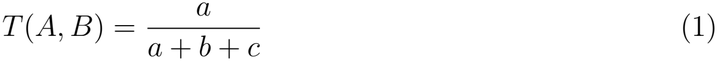

where *a* is the number of *on* bits common to both fingerprints, and *b* + *c* counts the *on*/*off* mismatches between them.

At first sight, this seems like a trivial task, since we just need to compare the query with every molecule in the library and keep the best matches. Even more, this comparison does not have to be done blindly, since the population counts of two fingerprints already bound the Tanimoto similarity that they can reach.^8^ This bound is behind the BitBound search of chemfp^9^ and the pruning of FPSim2,^10^ and it is the reason why exact top-1000 searches over 97 million PubChem fingerprints average 220 ms per query in the chemfp benchmarks. ^9,11^

However, the size of the libraries that are routinely used has changed considerably in the last few years. Make-on-demand collections now contain billions of molecules, and they are regularly used in ultra-large virtual screening campaigns.^12–17^ This growth affects both the time and the memory needed to search these libraries. For instance, one billion 2048-bit fingerprints occupy 238.4 GiB before storing a single identifier. Serving them entirely from memory requires at least this capacity, in addition to the identifiers and search workspace. GPU-based search likewise needs enough memory for the chosen fingerprint layout and its search state.^18^ The alternative is to leave the fingerprints on disk and scan them in pieces, as done by chemfp’s shardsearch, which loads one shard of targets at a time, searches it for a batch of queries, and then merges the results.^19^ With this strategy, Dalke reports 38 min 35 s for 1,000 exact top-2 queries, submitted as one batch, against 977 million GDB-13 fingerprints on a desktop.^20^ This corresponds to about 2.3 s per query, which shows that the cost of the scan can be very efficiently distributed over a batch of queries. A single query, on the other hand, still requires reading the whole collection. Thus, as the libraries keep growing, an exhaustive search needs either a large amount of memory or long waiting times.

We propose that clustering can help to alleviate this problem. Grouping similar molecules is routinely done to select representatives, quantify diversity, and navigate large collections.^21–23^ We have been working in this direction with the instant similarity (iSIM) framework,^24–26^ which compares an arbitrary number of molecules at the same time with a much more attractive *O*(*N*) scaling, and with the BitBIRCH algorithm, ^23,27^ which combines iSIM with a tree structure to cluster binary fingerprints in linear time. Its memory-efficient implementation, BitBIRCH-Lean,^28,29^ clustered 954 million ZINC-22 molecules in under 2.5 h on a single workstation. Recently, we showed that these clusters can be used for much more than just partitioning the data. For instance, clustering in the original fingerprint space before performing a dimensionality reduction allows simple linear projections to outperform nonlinear methods in the visualization of chemical space, ^30^ and BitBIRCH clusters can also be used to identify activity cliffs and smooth regions of structure–activity landscapes. ^31^ (Clustering is also behind the nested TMAPs that were recently used to map 9.6 billion structures from the Enamine REAL Database.^32^) Here, we explore whether the same clusters can also be used to find the neighbors of a molecule.

The main idea behind this work is that every cluster can be used as a search list. If a query is similar to the summary of a cluster, we open that cluster and score its members, otherwise, the cluster is skipped (Figure 1). This is the strategy behind the inverted-file (IVF) indices used for approximate nearest-neighbor search in other domains, ^33,34^ some of which keep the inverted lists on disk (SPANN), while related methods organize the data as a disk-backed graph (DiskANN).^35,36^ In cheminformatics, inverted indices over the individual bits of the fingerprints, as well as exact pruning bounds, have been proposed before, ^8,37–40^ and Dalke’s follow-up benchmark showed that the speed of RISC relative to chemfp’s BitBound depends on the density of the fingerprints.^41^ Zhu et al. benchmarked approximate indexes for molecular Tanimoto search,^42^ and billion-scale examples include direct fingerprint comparisons in Drugsniffer,^43^ *k*-d trees over lower-dimensional embeddings,^44^ and SpaceLight’s search over combinatorial fragment spaces. ^45^ In our approach, the lists are groups of related molecules, instead of individual bits or regions of an embedding. However, this also has some risks. For instance, a close analog of the query could be located at the edge of a cluster whose summary is not very similar to the query, in which case it would be missed. So, whether clusters make good search lists has to be determined numerically. In particular, we need to know how much of the library has to be opened to reach a given recall, how the lists should be summarized so that ranking them does not become too expensive, and how these results change as the library grows.

**Figure 1:**
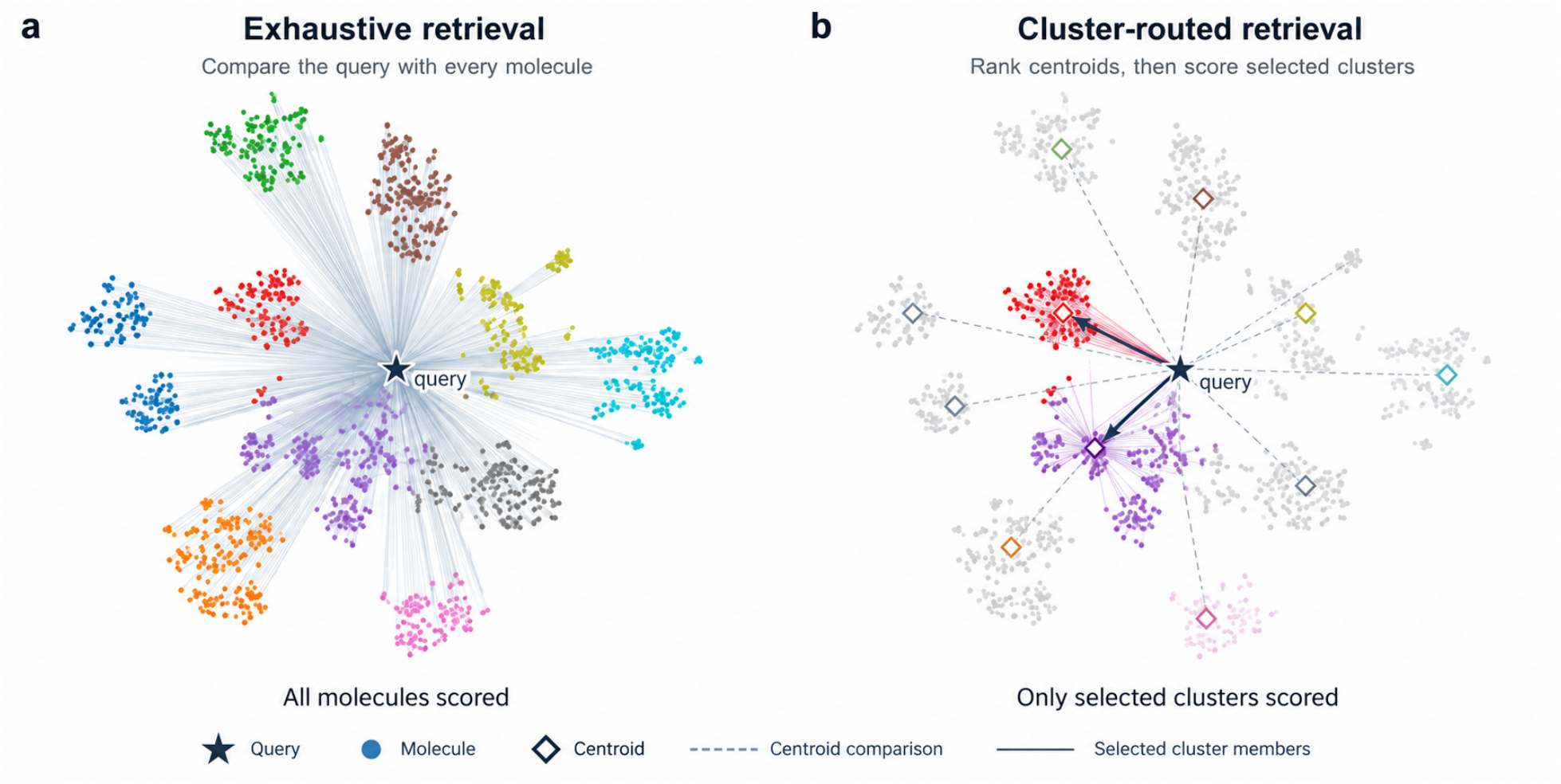
Schematic representation of (a) an exhaustive search, where the query is compared with every molecule in the library, and (b) a cluster-routed search, where the query is only compared with the cluster representatives (diamonds), the closest clusters are opened, and their members are scored exactly. The faded clusters are never read.

In this contribution, we study these questions for libraries with up to one billion molecules from the Enamine REAL database. First, we show how a BitBIRCH clustering can be transformed into an IVF index. For one billion molecules, the 3.55 million clusters found by BitBIRCH-Lean are split and grouped into 31,623 (∼√*N*) lists with balanced populations, which are then ranked by one of three “routers”. These routers have very different memory requirements, from 7.72 MiB for the router that keeps a single medoid per list, to 63.4 GiB for the router that keeps one bit-frequency summary for every 32 molecules. All these tools are now part of the open-source bblean package, ^46^ and we also describe how to go from a file of SMILES to the neighbors of a query. We compare the three routers on a single thread, then use the same queries and exhaustive reference answers to measure cloud search at four library sizes. For the object-storage case study, we also test two-stage routing, where coarse summaries shortlist the lists and fine summaries rank the shortlist. At one billion molecules this gave a roughly 31-fold speedup over the exhaustive top-1 scan at 95% observed recovery and a modeled cost of $0.97 per thousand queries. We examine how this gain depends on library size, neighborhood size, and the target recall.

## 2 Theory and Index Construction

### 2.1 iSIM and BitBIRCH

BitBIRCH’s efficiency is a result of two key ingredients: a tree structure that reduces the number of comparisons required to cluster the molecules, and a compact encoding of the cluster information, the bit feature (BF).^23,47^ For the *j*^th^ cluster, **X**^(^*^j^*^)^, the BF contains its number of molecules, *N_j_*, the indices of the molecules, mols*_j_*, the cluster centroid, **c***_j_*, and a vector with the (linear) sum of the columns of the fingerprints belonging to the cluster, **ls***_j_*. The centroid is just the “majority vote” over the members of the cluster:

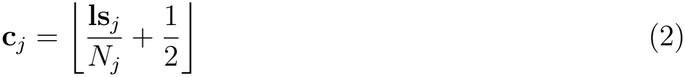

It is not necessary to store each individual fingerprint to determine key properties of the cluster, since iSIM allows us to calculate them using only *N_j_* and **ls***_j_*.^24^ In particular, if *k_r_* is the *r*^th^ component of **ls***_j_* (that is, the number of molecules in the cluster with the *r*^th^ bit *on*), the iSIM Tanimoto of the cluster is:

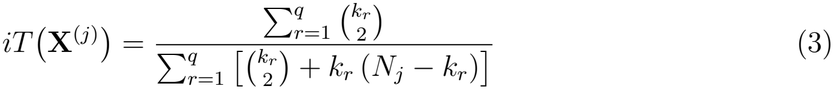

where *q* is the fingerprint length (*q* = 2048 in all the results discussed below). This ratio is a union-size-weighted average of the *N_j_*(*N_j_* − 1)*/*2 pairwise Tanimoto similarities, and approximates their unweighted mean.^24^ Moreover, the same formalism gives us a very efficient way to find the most representative molecule of a set.^48^ Notice that removing the molecule **x***_i_* only changes **ls***_j_* to **ls***_j_*−**x***_i_* and *N_j_* to *N_j_*−1, so the “complementary” similarity, *iT* (**X**^(^*^j^*^)^\{**x***_i_*}), can be calculated with *O*(*q*) operations. Then, the iSIM medoid is given by:

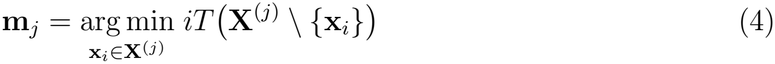

In other words, the medoid is the molecule whose removal decreases the average similarity of the set the most, and finding it costs *O*(*N_j_q*), instead of the *O*(*N_j_*^2^*q*) of a pairwise search. Finally, in the *diameter* merge criterion,^27^ a new molecule is only added to a cluster if the *iT* of the resulting set remains above a pre-specified similarity threshold, which controls how compact the clusters are.

The standard BitBIRCH algorithm is inherently sequential, so for ultra-large libraries we use the parallel, multi-round variant included in BitBIRCH-Lean.^28^ In short, the fingerprints are separated into batches that are clustered independently, and the resulting BFs are then combined through successive tree-merging rounds, which use a *tolerance-diameter* criterion to preserve the quality of the clusters. Two characteristics of the final partition are important for this work. First, every cluster has its own compact summary (*N_j_* and **ls***_j_*), so, in principle, we can estimate how similar a new molecule is to the members of a cluster without reading them. This is what allows us to use the clusters as search lists. Second, the cluster populations are very uneven, since BitBIRCH is designed to find tight groups of related molecules, and not groups with the same number of elements. This means that the clusters cannot be used directly as lists, as we discuss in Section 2.3.

### 2.2 Clusters as Search Lists

The basic recipe of a cluster-routed search is quite simple: (1) divide the library into lists, with the fingerprints and identifiers of the molecules in each list stored together; (2) describe each list with one or more compact representatives; (3) for a given query, compare it with the representatives to rank the lists; (4) open a fixed number of lists, *p*, from the top of the ranking, calculate the exact Tanimoto similarity between the query and all their members, and return the *k* most similar molecules. Notice that the similarity values returned by this procedure are exact, since they are calculated from the original fingerprints. The approximation only comes from the choice of the lists to open, since a true neighbor located in a list that was not opened will be missed. For this reason, we quantify the quality of a search with the *recall*, the fraction of the true *k* nearest neighbors that are recovered. If *G_k_*(*x*) denotes the exact *k* nearest neighbors of the query *x* in the whole library, and *C*(*x*) the molecules in the opened lists, then:

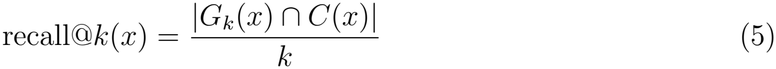

which we then average over the queries. Opening more lists increases the recall, but also the cost of the search.

Next, we need to decide how many lists to use. The simplest query cost model has two terms. At fixed fingerprint length the work to score the representatives is proportional to their number, *S*. Scoring the members of *p* similarly sized lists takes work proportional to *pN/L*, where *L* is the number of lists. Thus:

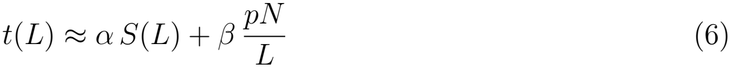

where *α* and *β* are the costs of scoring one representative and one molecule, respectively. It is easy to see that if every list has a fixed number of representatives, *S* = *sL*, eq 6 is minimized for:

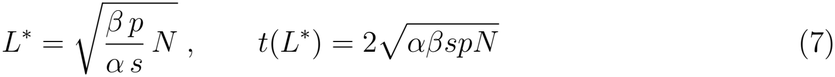

At fixed *p* and a fixed number of representatives per list, both terms at the optimum scale as √*N*. This motivates the *L* ≈ √*N* rule commonly used in the IVF literature,^33,34^ which we adopt throughout this work. The coarse router scores at most a fixed number of summaries per list, whereas the fine router scores a number of summaries that grows with *N* for a fixed target group size (Section 2.4). Sorting or selecting lists and reading their payloads add separate costs. The number of lists required at a given recall also changes with the library, so we measure the full query time across sizes (Section 5.3). For the fine router, balanced lists still bound the number of candidate fingerprints per list and permit selective, contiguous reads.

### 2.3 From BitBIRCH Clusters to Search Lists

The BitBIRCH clusters cannot be used directly as search lists, for two main reasons. First, there are too many of them. For one billion molecules we obtained 3,550,989 clusters, two orders of magnitude more than the 31,623 lists suggested by the √*N* rule. Second, their populations are uneven (median of 86 molecules, 95^th^ percentile of 1,122, and a most populated cluster with 101,049 molecules). This is problematic because the cost of opening a list is proportional to its population, so if a query is routed to a very large list, we will have to score tens of thousands of molecules that are not related to it. (As we have discussed before, the formation of a few very large clusters is a common feature of the methods with a “radial” character.^27^) We thus need a *coarsening* step that assembles the fine BitBIRCH clusters into a much smaller number of lists with similar populations, while trying to keep related clusters together. Notice the similarity with the BF reclustering strategies that we proposed to refine the BitBIRCH results,^27^ since in both cases the leaves of a first tree are used as the building blocks of a second partition. Algorithm S1 in the Supporting Information summarizes the following steps.

#### Capacities

For a library with *N* molecules we take *L* = ⌈√*N* ⌉ lists, so the average population of a list is *N/L*. From here, we define three limits:

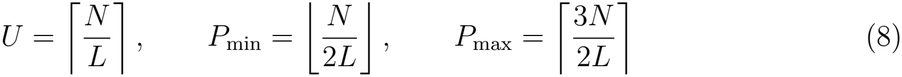

No building block is allowed to have more than *U* molecules, and every list must end with a population between *P*_min_ and *P*_max_. For *N* = 10^9^ this means *L* = *U* = 31,623, *P*_min_ = 15,811, and *P*_max_ = 47,434.

#### Step 1: Splitting the oversized clusters

Every cluster with more than *U* molecules is recursively bisected (only 106 clusters were in this situation for one billion molecules). To do this, we take a sample of (up to) 128 evenly spaced members of the cluster, calculate their centroid (eq 2), and select two “poles”, **a**, the sampled molecule that is the least similar to this centroid, and **b**, the sampled molecule that is the least similar to **a**. Then, every molecule **x** in the cluster gets the score *T* (**x**, **a**)−*T* (**x**, **b**), the molecules are sorted according to this score, and the sorted cluster is cut in two parts. If the cluster needs *r* = ⌈*n/U* ⌉ pieces, the two parts receive fractions ⌊*r/*2⌋*/r* and ⌈*r/*2⌉*/r* of the molecules, and the procedure is repeated on each of them until no piece exceeds *U*. Each piece gets a newly calculated centroid, while the clusters that did not have to be split keep their original BitBIRCH centroid. We will refer to the resulting building blocks (the unsplit clusters and the pieces of the oversized ones) as *units*. There are 3,551,104 units in the billion-molecule library.

#### Step 2: Selecting the seeds

Every list starts from a seed unit. To pick the *L* seeds, we consider the 4*L* most populated units and use a population-weighted variant of farthest-first traversal.^49^ At each iteration, we select the candidate unit, *u*, that maximizes:

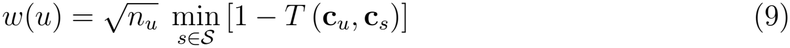

where *n_u_* and **c***_u_* are the population and the centroid of the unit, and S is the set of seeds chosen so far (the first seed is simply the most populated unit). In other words, we favor units that are well populated and, at the same time, far from all the previous seeds, which spreads the lists over the densest sectors of the chemical space. The centroid of each seed becomes the center of its list. It is important to note that this is a deterministic seeding heuristic, and not a *k*-means optimization, since the centers are never updated.

#### Step 3: Capacity-constrained assignment

The remaining units are processed in decreasing order of population (the largest units are the hardest ones to place, so they go first). Each unit is assigned to the list with the most similar center, as measured by the Tanimoto similarity between the centroid of the unit and the center of the list, among the lists that are *feasible*. In more mathematical terms, if *ℓ_j_* is the current population (or “load”) of list *j*, *R* is the number of molecules that are still unassigned, and *ν_j_* = max(0*, P*_min_ − *ℓ_j_*) is what list *j* still needs to reach its minimum, then list *j* is feasible for a unit with *n_u_* molecules if:

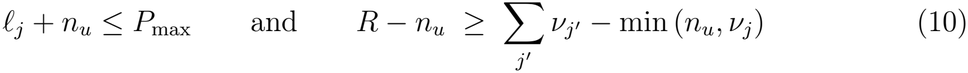

That is, the list has room for the complete unit, and after the assignment there are still enough unassigned molecules to bring every list up to *P*_min_. The second condition effectively reserves molecules for the lists that are still below *P*_min_, since without it the lists with the most “popular” centers would absorb most of the molecules, leaving other lists almost empty. If no list is feasible, the unit is divided among several lists in decreasing order of similarity. (This was never needed in the billion-molecule index, so there every list is a union of whole units.)

#### Step 4: Validation

Finally, the assignments are expanded into a label for each molecule, verifying that every molecule appears in exactly one list and that all the populations are within the [*P*_min_*, P*_max_] interval.

We want to highlight that no information about the queries is used in any of these steps. For one billion molecules, the complete coarsening took 64 min and produced lists with a mean population of 31,623 and a median of 30,122 molecules. The fact that the 95^th^ percentile of the populations coincides with *P*_max_ shows that the capacity constraints play an active role in the construction of the lists, since otherwise the populations would be much more uneven. This greedy procedure is the default in bblean, which also includes *k*-means (optionally weighted by the populations of the units, and on normalized centroids) and agglomerative clustering of the unit centroids as alternatives. We favor the greedy heuristic because it is the only one that bounds the populations of the lists (and, with them, the worst-case cost of opening a list), but a systematic comparison of these alternatives is beyond the scope of this contribution.

### 2.4 Ranking the Lists

The last component of the index is the representation that we use to rank the lists. The simplest option is to keep one representative per list, as depicted in Figure 1. However, a single molecule is a poor description of a list with tens of thousands of molecules coming from ∼100 different clusters. The BF suggests a better alternative, since the linear sum **ls***_j_* tells us how often each bit is *on* among the members of a group, which is much more information than what we can get from any single molecule. The disadvantage is the memory, since a dense bit-frequency vector takes one byte per bit (eight times the size of a packed fingerprint). bblean offers three ways to rank the lists, which we call *routers* (Figure 2), and which differ in the number and type of representatives that they use.

**Figure 2:**
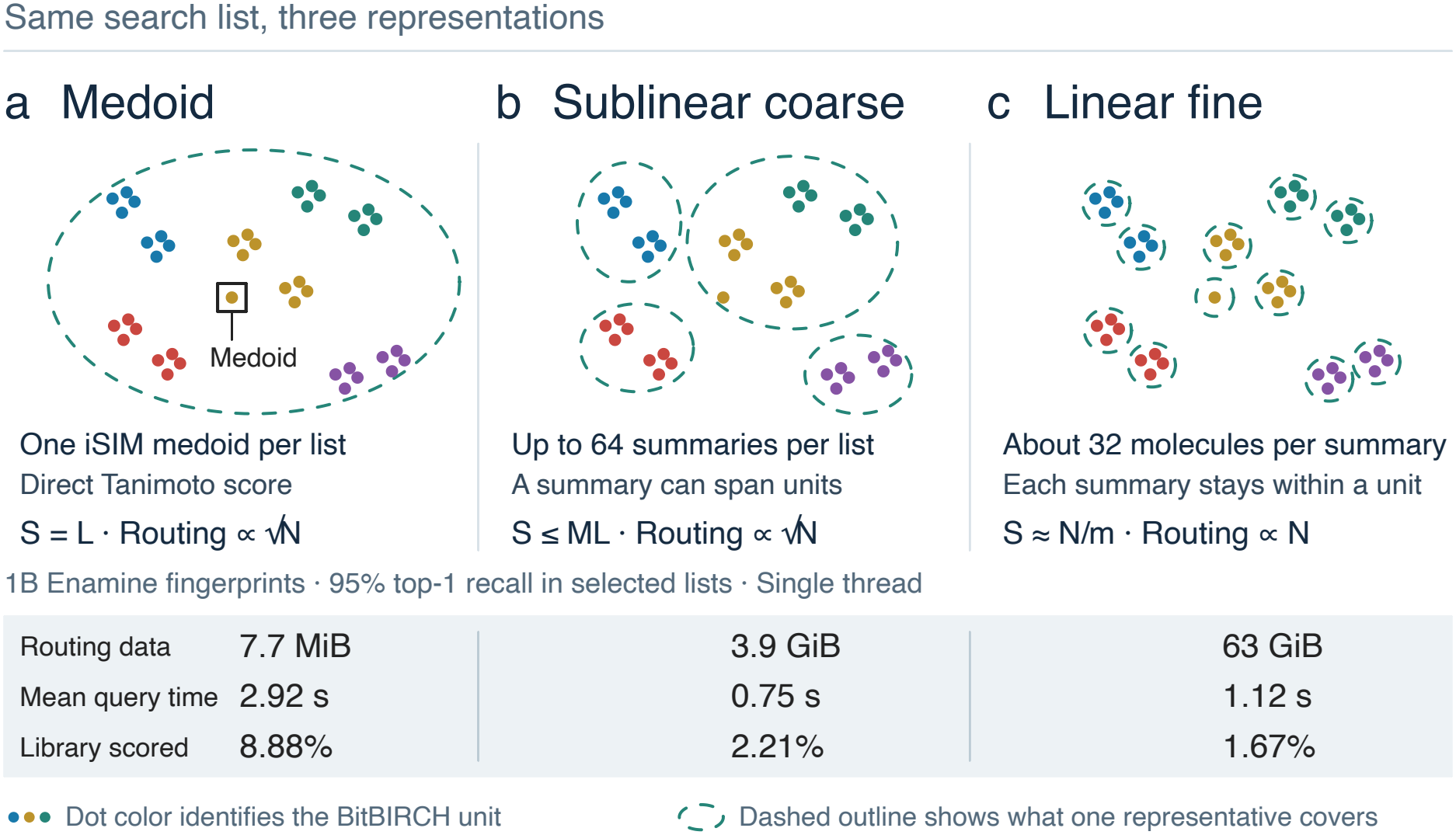
The three routers of bblean, on the same example list *j*, whose molecules are colored by the BitBIRCH unit they come from. (a) The medoid router keeps one iSIM medoid per list (eq 4). (b) The sublinear coarse router divides each list into min(*n_j_, M*) summaries, regardless of its units. (c) The linear fine router divides each unit into summaries of ∼*m* molecules. The square marks the medoid. Each dashed ellipse encloses the molecules covered by one representative. The table shows routing data, mean query time, and the fraction scored for one billion 2048-bit Enamine fingerprints on one thread. Each router was timed at the first list prefix containing the exact nearest neighbor for 95% of the 100 queries.

#### Medoid

Each list is represented by its iSIM medoid, **m***_j_* (eq 4), and the score of the list is simply *T* (**q**, **m***_j_*). With *S* = *L* representatives of *q/*8 bytes each, this is the cheapest router, with only 7.72 MiB for one billion molecules, which can fit in the last-level cache of many modern processors.

#### Summaries

The other two routers describe a list with several *summaries*. A summary, *u*, is a group of molecules of the list, for which we store its population, *n_u_*, the mean number of *on* bits of its members, *p̅_u_*, and the frequency of every bit, *f_ub_* = *k_ub_/n_u_* (that is, the linear sum of the group divided by its population). To divide a set of molecules into *s* summaries, we take an evenly spaced sample of (up to) 64*s* molecules, select *s* centers from it by farthest-first traversal (starting from the first member of the set), and then perform two passes in which every molecule of the set is assigned to its most similar center and the centers are updated as the centroids (eq 2) of their current members (Algorithm S2 in the Supporting Information). The two routers differ in *which* set is divided, and into how many summaries:

- *Sublinear coarse* divides each list *j*, as a whole, into min(*n_j_, M*) summaries (*M* = 64 by default). The number of summaries is thus capped at *ML*. At fixed *M*, this cap grows with the number of lists, *L* ≈ √*N*.
- *Linear fine* divides each unit inside a list into ⌈*n*_unit_*/m*⌉ summaries (*m* = 32 by default), so summaries never mix units. The number of summaries is *S* ≈ *N/m*, plus at most one partial summary per unit, which grows as *N*. For one billion molecules this means 33,033,351 summaries, with ∼30 molecules each on average. (For one million molecules, where most units are small, the partial summaries dominate, and there are 137,010 summaries of ∼7 molecules.)

In bblean, the frequencies are quantized to one byte, *f̂_ub_* = round(255*f_ub_*), and stored as a *q* × *S* matrix, so the frequencies of a given bit across all the summaries are contiguous in memory. This is a very convenient arrangement, since a query only has to read the |*Q*| rows corresponding to its *on* bits, that is, |*Q*| *S* bytes. (The object-storage engine of Section 2.5 uses a sparser, 3-bit version of the same summaries.) Table 1 collects the resulting costs.

**Table 1:** Representatives, Routing Cost, and Routing Memory of the Routers*^a^*.

| router | representatives, *S* | reads per query | memory, *N* = 10<sup>9</sup> |  |
|  |  |  | formula | size |
|---|---|---|---|---|
| medoid | *L* | *L* *q*/8 bytes | *Lq*/8 | 7.72 MiB |
| sublinear coarse, *M* = 32 | ≤ 32*L* | \|*Q*\| *S* bytes | *qS* | 1.94 GiB |
| sublinear coarse, *M* = 64 (default) | ≤ 64*L* | \|*Q*\| *S* bytes | *qS* | 3.88 GiB |
| linear fine, *m* = 32 | ≈ *N*/32 + units | \|*Q*\| *S* bytes | *qS* | 63.4 GiB |
| linear fine, 3-bit sparse (S3 engine) | 33,033,351 | posting lists of *Q* | sparse | 14.1 GB |

<sup>*a*</sup>*L* = ⌈√*N* ⌉ lists, *q* = 2048 bits, and \|*Q*\| *on* bits in the query. The sizes of the bblean routers correspond to the measured routing data (Section 5.1); the last row is the sparse fine router used in the object-storage case study (Section 2.5).

#### Scoring a summary

Notice that we want to find the lists that contain at least one molecule that is very similar to the query, which is not the same as finding the lists that are the most similar to the query on average. If *Q* is the set of bits that are *on* in the query, for every summary we accumulate:

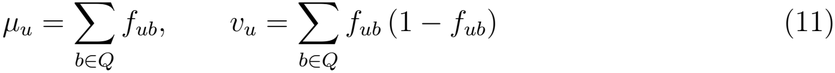

Here *µ_u_* is the expected number of bits that a member of the summary has in common with the query, and *v_u_* is the variance of this number if the bits were independent. The score of the summary is then calculated as:

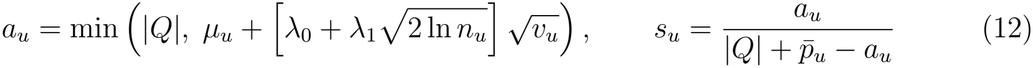

with *λ*_0_ = 2 and *λ*_1_ = 0.75 by default. That is, *s_u_* is the Tanimoto similarity (eq 1) that a molecule with the mean popcount of the summary would have with the query if they shared *a_u_* bits. The √(2 ln *n_u_*) term is the leading approximation to the expected maximum of *n_u_* draws from a normal distribution, so *a_u_* estimates the intersection of the *best* member of the summary, instead of the average one. Finally, the score of a list is the best score of its summaries, *σ_j_*= max*_u∈j_ s_u_*, the lists are sorted by decreasing score, and the top *p* are opened. It is important to emphasize, however, that eq 12 is a heuristic, and not an upper bound. We know that the bits of molecular fingerprints are far from independent (which is, for instance, why simple Bernoulli estimates of the variance of the similarities fail for real molecules^50–52^), so the *λ* multipliers were set empirically (both can be changed at query time), and *σ_j_* does not provide any guarantee about the lists that were not opened.

### 2.5 Storing and Scoring the Lists

Once the lists are built, the fingerprints are reorganized so that all the members of a list are stored next to each other (the lists are written largest first, together with the original index of every molecule). Opening a list then means reading one contiguous block, and the candidates of a query are simply the members of its *p* selected lists. bblean offers two formats for these blocks. The first one is just the packed fingerprints, *q/*8 = 256 bytes per molecule, for which the intersection with the query is the popcount of a bitwise AND. The second one, which is the default, is a compact encoding inspired by the delta-encoded posting lists of text search engines. If the *on* bits of a fingerprint are at positions *p*_1_ *< p*_2_ *<* · · · *< p_c_*, we store its popcount, *c*, and the gaps:

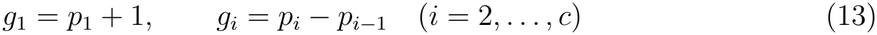

using one byte for each of them (a gap larger than 255 is stored as a 0, and its value is kept in a separate array of escapes). Since all the gaps are positive, the positions are recovered as 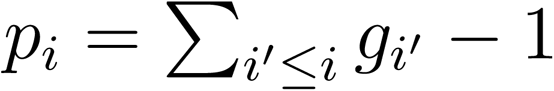, and the Tanimoto similarity with the query follows from:

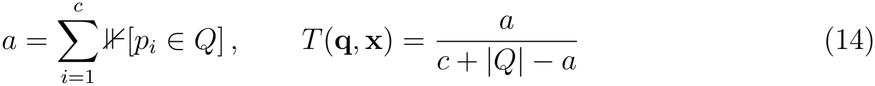

In other words, a molecule takes ≈ *c* + 2 bytes instead of *q/*8, which, for ECFP4 fingerprints with a few tens of *on* bits, makes the stored fingerprints around four times smaller, albeit with a 15–20% slower scoring. (For instance, a fingerprint with *on* bits at positions 2, 7, and 13 is stored as the gaps 3, 5, and 6, with *c* = 3.) Both formats are memory-mapped, so the operating system only brings into memory the blocks that are actually opened.

#### Serving the lists from object storage

The compressed lists can be read by byte range from an object store like S3 or by file offset from a local file on SSD or HDD (Figure 3). The fingerprints, identifiers, and popcounts are compressed separately with Zstandard, ^53^ using smaller blocks for selective reads and larger ones for the exhaustive controls. Opening a list requires one or a few contiguous byte ranges. Adjacent ranges can be fetched together in one request.^54^ A block can contain molecules from adjacent lists, which are discarded before scoring. The fetched bytes, the decoded molecules, and the scored candidates are therefore measured separately. The sparse fine router uses 3-bit quantized frequencies and occupies 14.1 GB at one billion molecules. In the two-stage variants, coarse summaries first select a shortlist of *h* lists, and the sparse fine scorer then reranks those lists before the first *p* ≤ *h* are opened. The Supporting Information gives the byte layout, directory, and quantization details.

**Figure 3:**
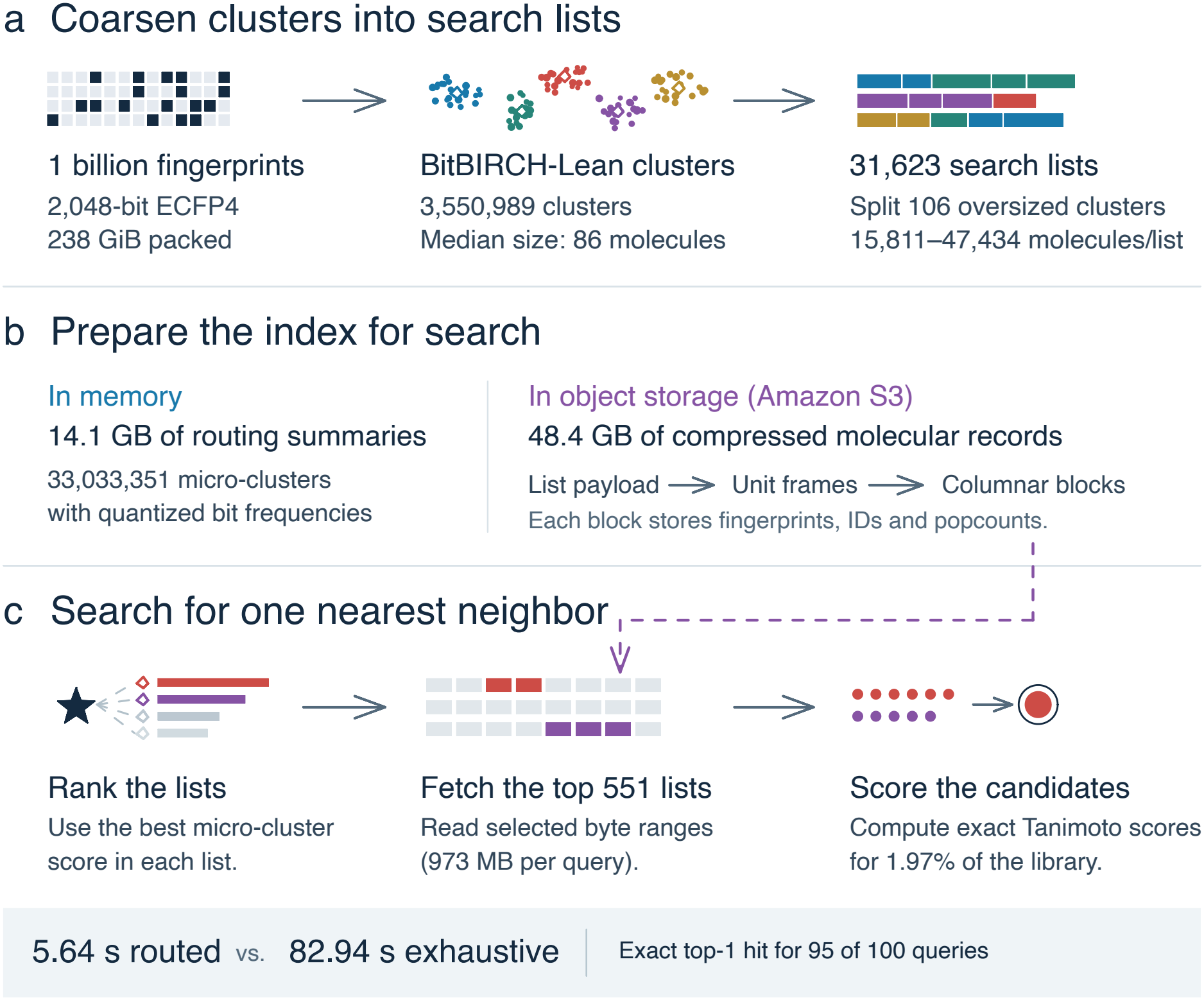
Index construction and top-1 search at one billion molecules, using the fine router. (a) BitBIRCH clusters are grouped into 31,623 lists. (b) Fine summaries remain in memory and the compressed fingerprints, identifiers, and popcounts are stored by list in compressed blocks. (c) The top 551 lists are fetched by byte range (dashed arrow). The procedure fetched 973 MB on average, scored 1.97% of the library, and recovered the exact nearest neighbor for 95 of 100 queries. Mean search times were 5.64 s for fine routing and 82.94 s for the exhaustive top-1 scan.

## 3 Computational Methods

### 3.1 Data

We sampled one billion molecules from an archived copy of the enumerated Enamine REAL Database.^16^ The copy used here contained 9,557,693,455 structures distributed over 97,764 compressed shards. The selection was done with per-shard quotas and sampling without replacement, so all the shards are evenly represented (no deduplication of the sampled structures was attempted, but for the purposes of this study this was not an essential step). The molecules were represented with 2048-bit Morgan fingerprints of radius 2 (ECFP4),^5^ generated with RDKit 2026.09.1^55^ without chirality, and packed into 256 bytes per molecule. To study how the results depend on the size of the library, we also considered nested, uniformly sampled, subsets with one, ten, and one hundred million molecules, which were clustered and indexed in the same way.

Both benchmark implementations used one ordered panel of 100 Enamine REAL queries whose source records are outside the indexed sample. At each library size, the 100 packed query fingerprints and the exhaustive top-1000 identifiers and Tanimoto scores agree between the two implementations. The exhaustive references exclude fingerprints with *T* = 1 and break score ties by increasing original identifier. Recall in eq 5 counts those reference identifiers, with equal weight per query. The Supporting Information identifies the four library versions and the query panel (Section S1 and Table S7). The two implementations build their own indexes and may select different list budgets.

### 3.2 Clustering and Index Construction

The fine clustering was done with the multi-round implementation of BitBIRCH-Lean,^28,29^ using a similarity threshold of 0.30 and a branching factor of 3500. This is the default threshold of BitBIRCH-Lean for ECFP4 fingerprints, whose similarity values are much lower than those obtained with, for instance, RDKit fingerprints. It is also very close to the 0.31 that we obtained from an iSIM and iSIM-sigma analysis of a ChEMBL subset represented with ECFP4.^50^ The one billion fingerprints were distributed over 100 files, which were initially clustered by twelve parallel workers with the diameter merge criterion and a full refinement. The resulting trees were then combined in four intermediate merging rounds (with four workers) and a final merge, always with the tolerance-diameter criterion and a tolerance of 0.05. The clustering took 3 h 42 min, including the merging rounds and the validation of the cluster memberships, with a peak memory (summed over all the processes) of 41 GiB. This time does not include the generation of the fingerprints from the SMILES, nor the 39 min required to repack them into the input files. The lists were then built as described in Section 2.3, with 1000, 3163, 10,000, and 31,623 lists for the libraries with 10^6^, 10^7^, 10^8^, and 10^9^ molecules, respectively. Table S10 in the Supporting Information summarizes the construction of the billion-molecule index used in the object-storage case study, and the complete record of parameters and verifications can be found in Section S5 of the Supporting Information.

### 3.3 Single-Thread Router Benchmarks

The routers were compared on a workstation with an AMD Ryzen Threadripper 7970X processor (32 cores, with AVX-512 vector popcount), using one thread and a warmed local page cache. We considered the medoid, sublinear coarse (*M* = 64 and *M* = 32), and linear fine (*m* = 32) routers, for all four library sizes and for 1, 10, 100, and 1000 neighbors. At each tested number of opened lists, we recorded mean reference-ID recall from list membership, the fraction of the library scored, and the reciprocal of the mean serial-query time. The representative-scoring and list-sorting times were recorded separately. All plotted speedups use the same exhaustive single-thread top-1000 scan for a given library. The complete curves are given in Section S2 of the Supporting Information.

### 3.4 Object-Storage Case Study

#### Hardware and execution

We used matched r7i.4xlarge instances (16 vCPUs and 128 GiB of RAM) in AWS us-east-1, in the same region as the Amazon S3 bucket holding the index. Each search used a 32 GiB process-group memory limit, up to 32 concurrent I/O tasks, four decoding workers, and one scoring thread. The payload was uncached on the client and the connection pool was refreshed between queries. Timings cover routing, transfer, decompression, exact candidate scoring, and merging. Initialization, including loading the resident summaries, was measured separately. The largest sampled process RSS in the campaign was 14.9 GiB.

#### Calibration and timing

We used the common panel and exhaustive references described above. For each size, router, and output depth, we selected the smallest integer prefix of the list ranking that reached 95% mean recall on that panel. For two-stage routing we first chose the smallest tested shortlist width that could reach the target, then reranked within it and calibrated the number of lists to open. We timed serial S3 searches for *k* = 1 and 10; each setting had two repetitions per query, and each routed search and its same-depth exhaustive control ran on the same host for a given query. We averaged repetitions within query and report means across queries. The speedup is the ratio of the two means, with 95% confidence intervals from paired resampling by query. We also timed fixed 109-list settings. At *k* = 100 and 1000 we measured reference recovery, candidate work, and returned Tanimoto scores by exact replay of the selected lists.

#### Exhaustive control and correctness

The exhaustive control reads the whole collection from the same bucket using the larger-block layout, the same decoder, and the same packed Tanimoto scorer. Its returned identifiers and scores agree with the independent exact reference. For each routed timing, reference-ID recall calculated from the returned hits agreed with recovery calculated from the selected lists. The request counts include chargeable GET attempts, including retries, and transferred bytes denote observed response bodies in decimal MB.

### 3.5 Cost Model

For each search workload, we estimate the cost of 1,000 separately served queries from the measured per-query EC2 runtime and S3 GET count:

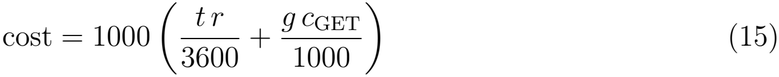

where *t* is the mean query time (in seconds), *r* = $1.0584 per hour is the on-demand rate of the instance, *g* is the mean number of GET requests per query, and *c*_GET_ = $0.0004 per thousand requests. Storage is priced at $0.023 per GiB-month for S3 Standard (AWS bills in binary gigabytes) and $0.08 per GiB-month for gp3 volumes, and the servers used for comparison correspond to 730 h of on-demand use of r7i.4xlarge (128 GiB), r7i.8xlarge (256 GiB), and g6e.48xlarge (1.5 TiB of RAM and eight GPUs) instances. We use the us-east-1 AWS Price List API snapshot retrieved on 1 December 2026, effective 1 November 2026.^56–58^ All search hosts are normalized to the same On-Demand rate. It does not include the construction or the initialization of the index, idle compute, root volumes, PUT requests, replication, egress, or any network intermediary, and it assumes that the traffic between S3 and EC2 within one region is free.

## 4 Running the Pipeline

The native IVF pipeline used in the single-thread benchmarks is available in bblean. ^46^ The benchmarks used bblean.ivf at revision e566615. The persistent SearchIndex interface is a separate implementation. After fingerprinting and clustering, bb build-idx builds the index and bb query-idx searches it. The Python entry point is IVFIndex.search. Section S7 of the Supporting Information gives the commands and their options.

The only parameter that has to be tuned at query time is *p*. Notice that its default value (*p* = 1) is only meant for a quick look at the library, and that the threshold option only filters the molecules that were scored, so it does not turn the routed search into an exact threshold search (Section 5.6). The simplest way to choose *p* is to use a panel of representative queries (Algorithm S3 in the Supporting Information). Since opening all the lists (*p* = *L*) is equivalent to an exhaustive search, the exact neighbors of the panel can be obtained with the index itself, and then we just need to find the smallest *p* that reaches the desired recall.

The case study uses a separate research engine that implements the same list-based search. It reads compressed columnar blocks by byte range from the bucket and scores the selected fingerprints exactly. The Supporting Information describes the files used by each stage.

## 5 Results and Discussion

### 5.1 Selectivity versus Routing Cost

We begin by comparing the three routers on a single thread, which allows us to focus on the work done per query. Figure 4 shows how much of the library has to be scored to reach a given recall. Notice that, at high recall, the three routers follow the same order for all the library sizes and neighborhoods, with linear fine ≥ sublinear coarse *>* medoid. For one billion molecules, reaching 95% nearest-neighbor recall requires scoring 1.67% of the library with the linear fine router, 2.21% with the sublinear coarse router, and 8.88% with the medoid router. For ten neighbors, these fractions are 1.97, 4.00, and 14.30%, respectively. In other words, at one billion molecules a single medoid needs about four times more work than 64 summaries to find the same neighbors, which confirms that one molecule is a poor description of a list formed by ∼100 clusters. On the other hand, the selectivity that we lose when we replace one summary per 32 molecules by 64 summaries per list (that is, ∼33 million summaries by ∼2 million) is surprisingly small, since the corresponding curves are within a factor of about two of each other, and they practically overlap for 100 and 1000 neighbors (Section 5.2).

**Figure 4:**
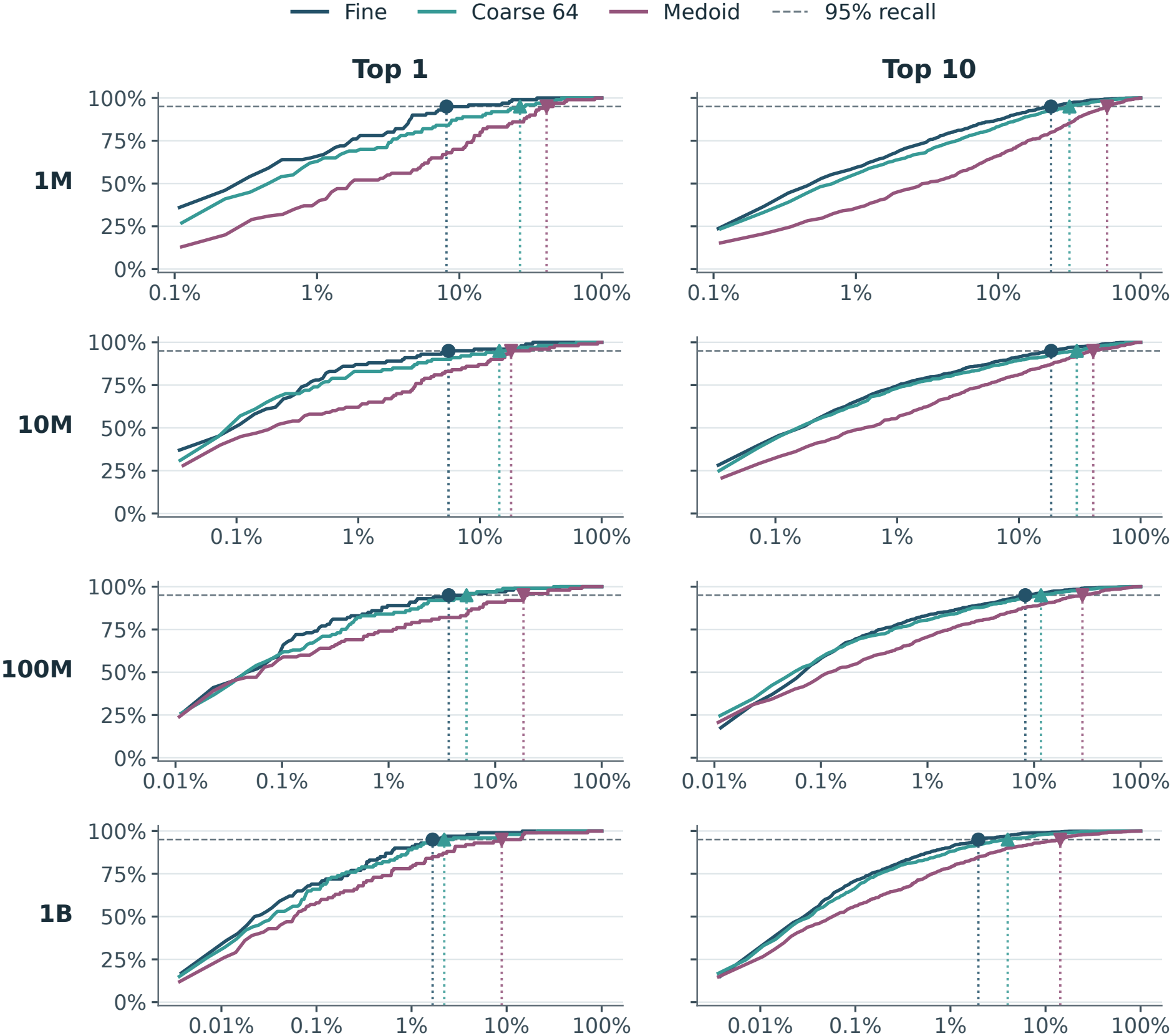
Mean reference-ID recall versus the mean fraction of the library scored for the nearest neighbor (left) and the ten nearest neighbors (right). Rows give the library size. Markers show the first list prefix reaching at least 95% recall. Dotted vertical guides indicate the fraction scored at that point. Recall is reference-ID coverage of the selected lists.

However, a search also has to score the representatives and rank the lists. Figure 5 shows the representative-scoring step on its own. At one billion molecules, it takes about 541 ms per query for the linear fine router, 26.4 ms for sublinear coarse, and 0.187 ms for medoid. The corresponding routing data occupy 63.4 GiB, 3.88 GiB, and 7.72 MiB. Over the four sizes, the scoring times grow as *N* ^0.84^, *N* ^0.52^, and *N* ^0.49^, respectively. The time to score the fine summaries at one billion molecules exceeds the exhaustive scan time for ten million. It also limits the speedup of the fine router at one billion to about 62-fold over the common top-1000 scan, even if very few lists are opened. We see a related cost in the S3 engine, where ranking 33 million fine summaries took 2.26 s out of the 5.64 s top-1 query time (Section 5.4).

**Figure 5:**
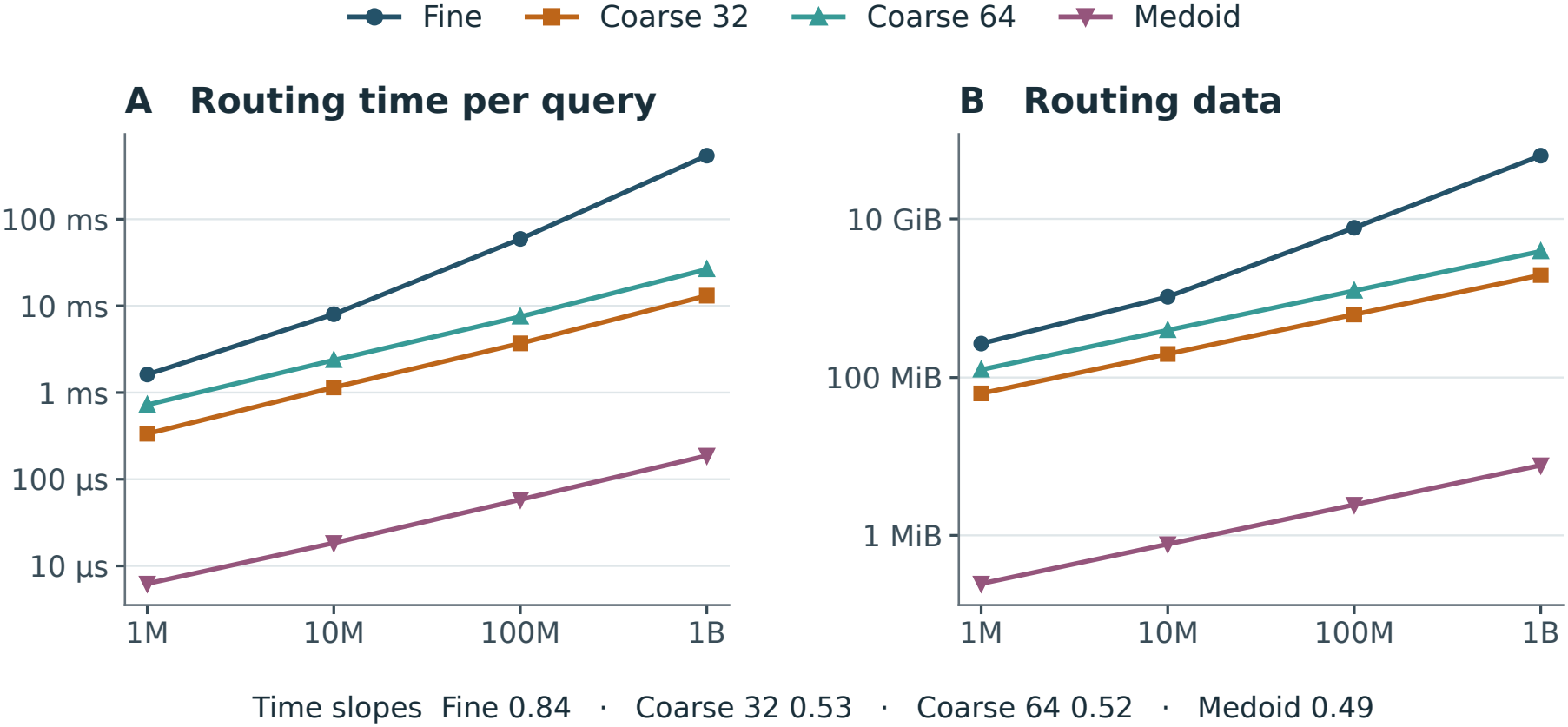
(a) Time needed to score all the representatives of a query (single thread) and (b) size of the routing data, as functions of the size of the library. The slopes are log–log fits over the four sizes. List sorting was timed separately. “Sublinear coarse 64” is the default router of bblean, and “sublinear coarse 32” uses half the summaries per list.

Figure 6 shows how the representative-scoring cost and selectivity affect query throughput. At one million molecules the fine router has the highest throughput near 95% nearest-neighbor recall. Its 137,011 summaries can be scored quickly, so the better selectivity helps. At one billion molecules, near that operating point the sublinear coarse router takes roughly 0.75 s per query, compared with 1.12 s for fine and 2.92 s for medoid. At lower recall, the medoid’s smaller routing cost can make it the fastest choice, as seen near 50% top-1 recall. Reducing the coarse cap from 64 to 32 also cuts the representative-scoring time and the routing memory. At the one-billion, 95% top-1 operating point, the additional candidates outweigh that saving in the single-thread benchmark (Section S2).

**Figure 6:**
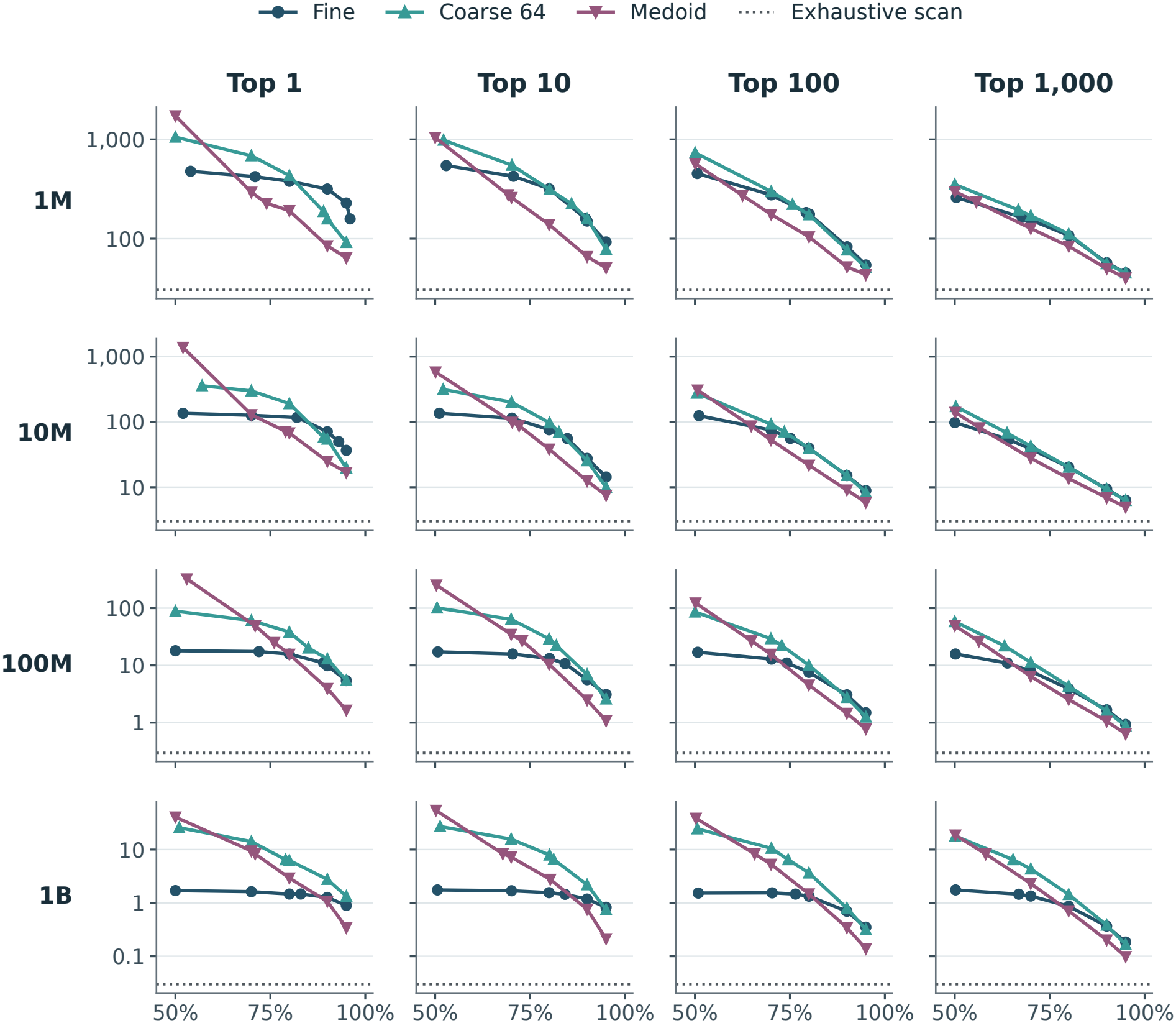
Single-thread queries per second (QPS) versus mean reference-ID recall for three routers. Rows give the library size and columns give the number of neighbors requested. Recall is reference-ID coverage of the selected lists. The dotted line gives the reciprocal mean time of the common exhaustive top-1000 scan.

### 5.2 Wide Neighborhoods

Figure 7 shows the results for one billion molecules and different numbers of neighbors. As expected, broader neighborhoods are more expensive. Reaching 95% recall with the linear fine router requires scoring 1.67, 1.97, 7.05, and 14.80% of the library for 1, 10, 100, and 1000 neighbors, so the speedup over the exhaustive scan decreases from 30.0 to 27.8, 11.7, and 6.2-fold. The sublinear coarse router follows the same trend (44.6, 25.1, 10.7, and 5.6-fold), and the medoid router is slower than both of them (11.5, 7.1, 4.7, and 3.3-fold). The right-hand panels also show a clear difference between the routers at moderate recalls. As the target recall decreases, the speedups of the sublinear coarse and medoid routers increase rapidly, reaching a few hundred-fold at 70% recall, and ∼862- and ∼1364-fold, respectively, at ∼50% recall for the nearest neighbor. The linear fine router, on the other hand, remains at ∼57-fold, since its speed is limited by its routing cost.

**Figure 7:**
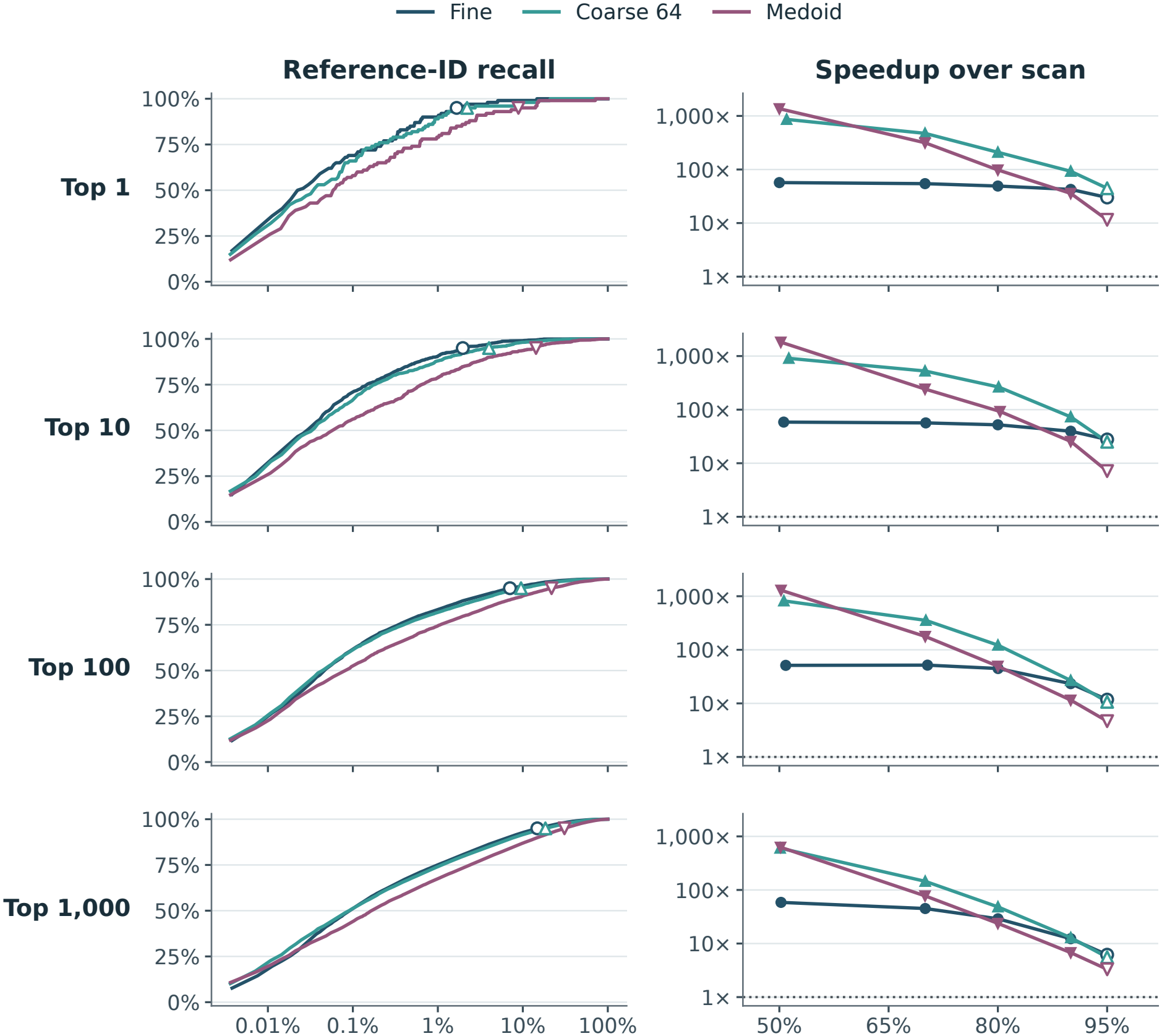
Single-thread search of one billion molecules. Left panels show mean reference-ID recall versus the mean fraction of the library scored. Right panels show speedup over the common exhaustive top-1000 scan versus mean reference-ID recall. Rows give the number of neighbors requested. Open markers indicate the 95% recall operating points.

The left-hand panels explain why the efficiency decreases with *k*. The nearest neighbors of a query are usually found in its top-ranked lists, but the hundredth or thousandth neighbor is often located in a list with a much lower rank, and opening that list requires scoring tens of thousands of molecules that are not neighbors of the query. Essentially, the routed search is best suited to quickly find a few close analogs, rather than to retrieve all the molecules within a wide similarity range.

### 5.3 Library Size

An important question is how these speedups change with the size of the library. Figure 8 shows the query times at 95% recall for the four library sizes. The exhaustive scan grows linearly, as expected (slope of 1.00, from 0.0328 to 33.53 s), while the routed searches grow with slopes between 0.61 and 0.80. The smallest exponent corresponds to the sublinear coarse router for the nearest neighbor (0.61), whose query time only goes from 10.91 ms to 0.75 s while the library grows a thousand-fold, so its speedup increases from 3.0- to 44.6-fold. On the other hand, the linear fine router is the fastest one for one million molecules (4.37 ms, 7.5-fold), but its query time grows with a slope of 0.81 (very close to the 0.84 of its routing step), so it roughly ties the sublinear coarse router at one hundred million molecules (both are ∼18-fold faster than the scan) and is slower at one billion. The ten-neighbor searches show the same trend (Figure 9). The fraction of the library that the linear fine router has to score to reach 95% recall decreases from 23.47% for one million molecules to 18.42, 8.28, and 1.97% for ten million, one hundred million, and one billion, respectively, and its speedup increases from 3.0- to 27.8-fold.

**Figure 8:**
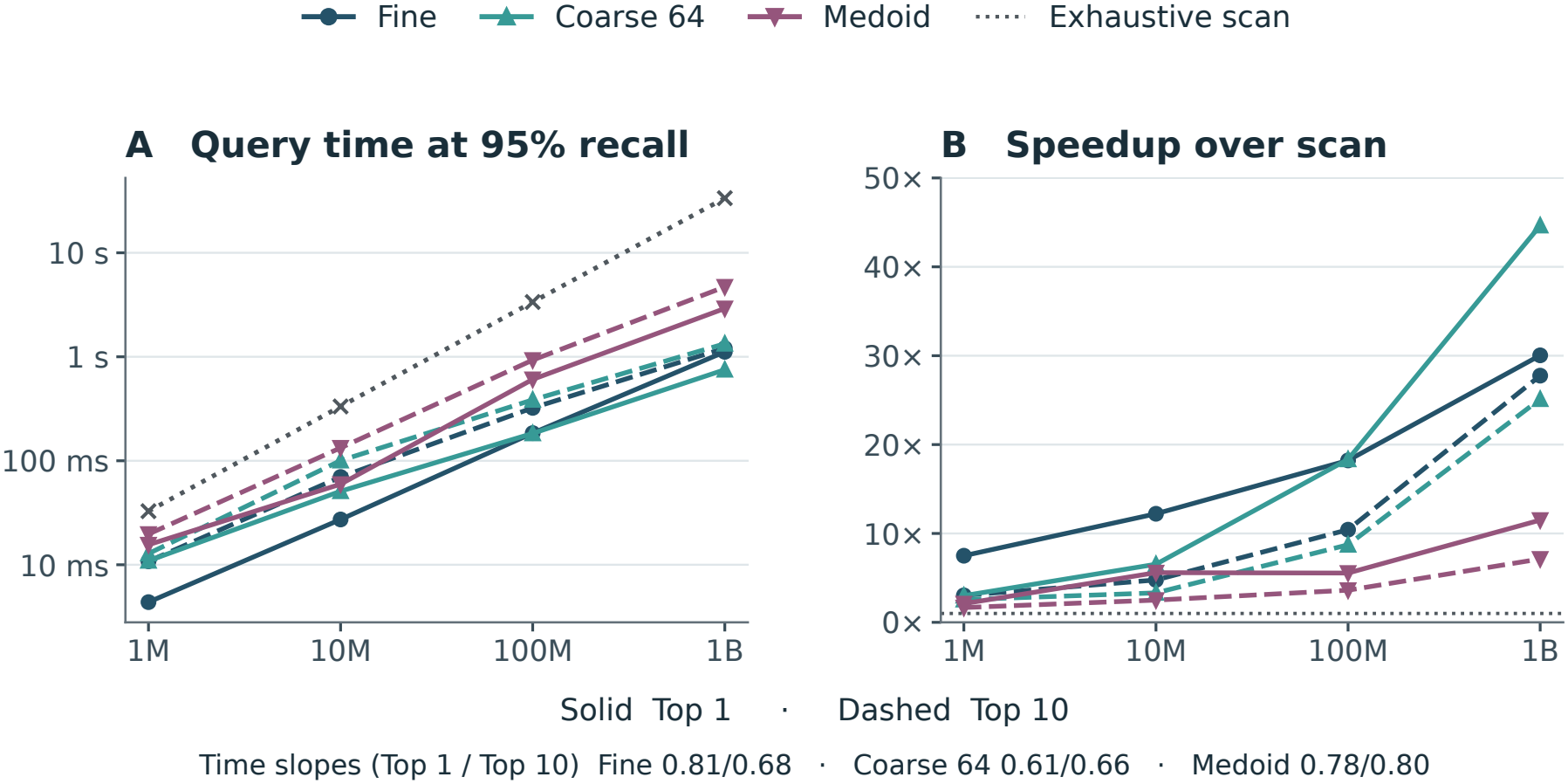
(a) Single-thread query times at 95% mean reference-ID recall from the selected lists for 1 (solid) and 10 (dashed) neighbors, with the common exhaustive top-1000 scan for each of the four library sizes. Slopes are log–log fits. (b) Speedups over that scan.

**Figure 9:**
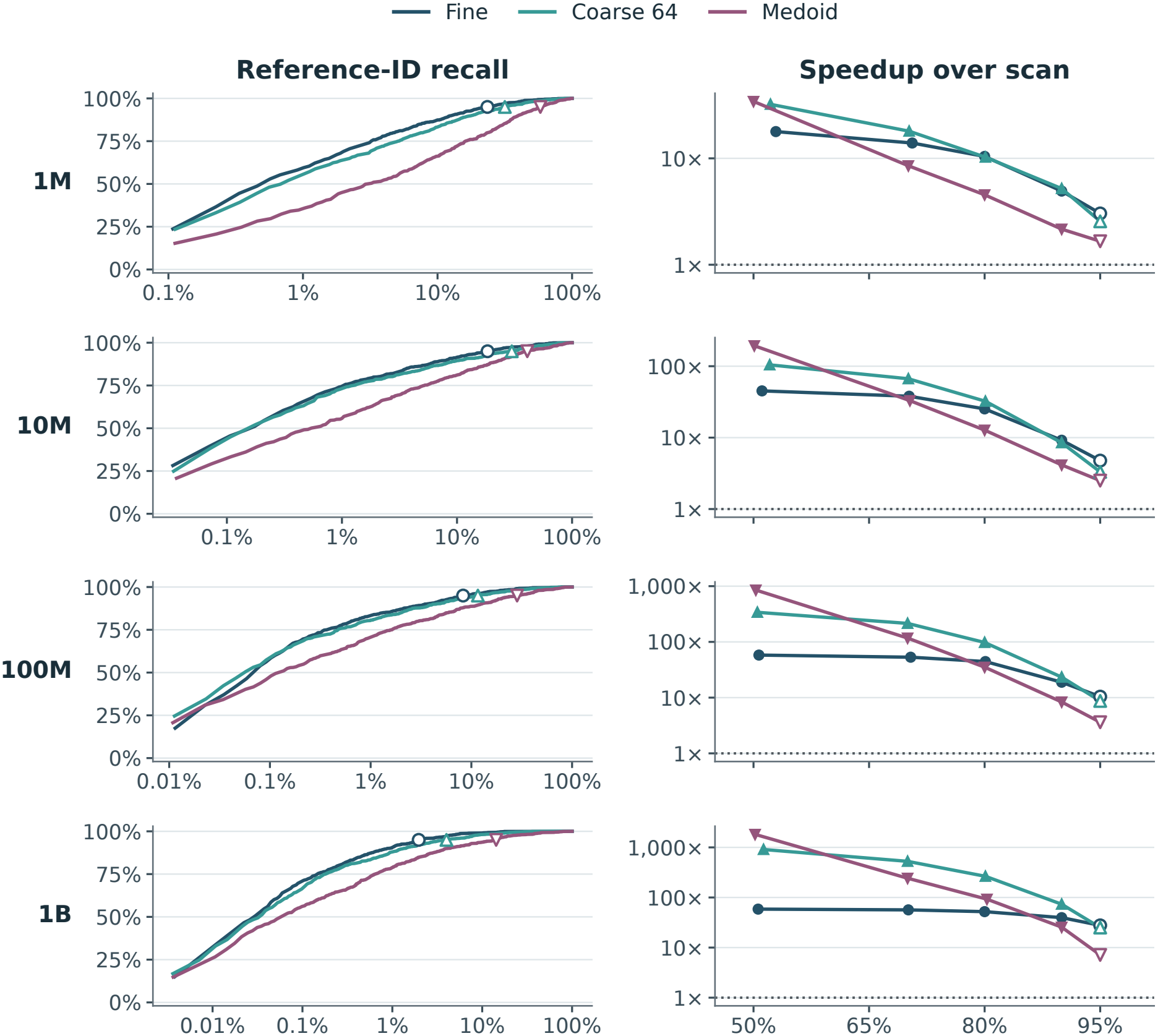
Single-thread ten-neighbor retrieval across the four library sizes. Left panels show mean reference-ID recall versus the mean fraction of the library scored. Right panels show speedup over the common exhaustive top-1000 scan versus mean reference-ID recall. Open markers indicate the 95% recall operating points.

The fraction of the library required for a given recall also decreases with scale in the object-storage index (Figure 10). For the fine router, at 95% top-1 recall this fraction decreases from 9.15% at one million molecules to 1.97% at one billion. The corresponding fractions decrease from 23.51 to 2.07% for ten neighbors and from 56.24 to 15.68% for a thousand neighbors (Table S1).

**Figure 10:**
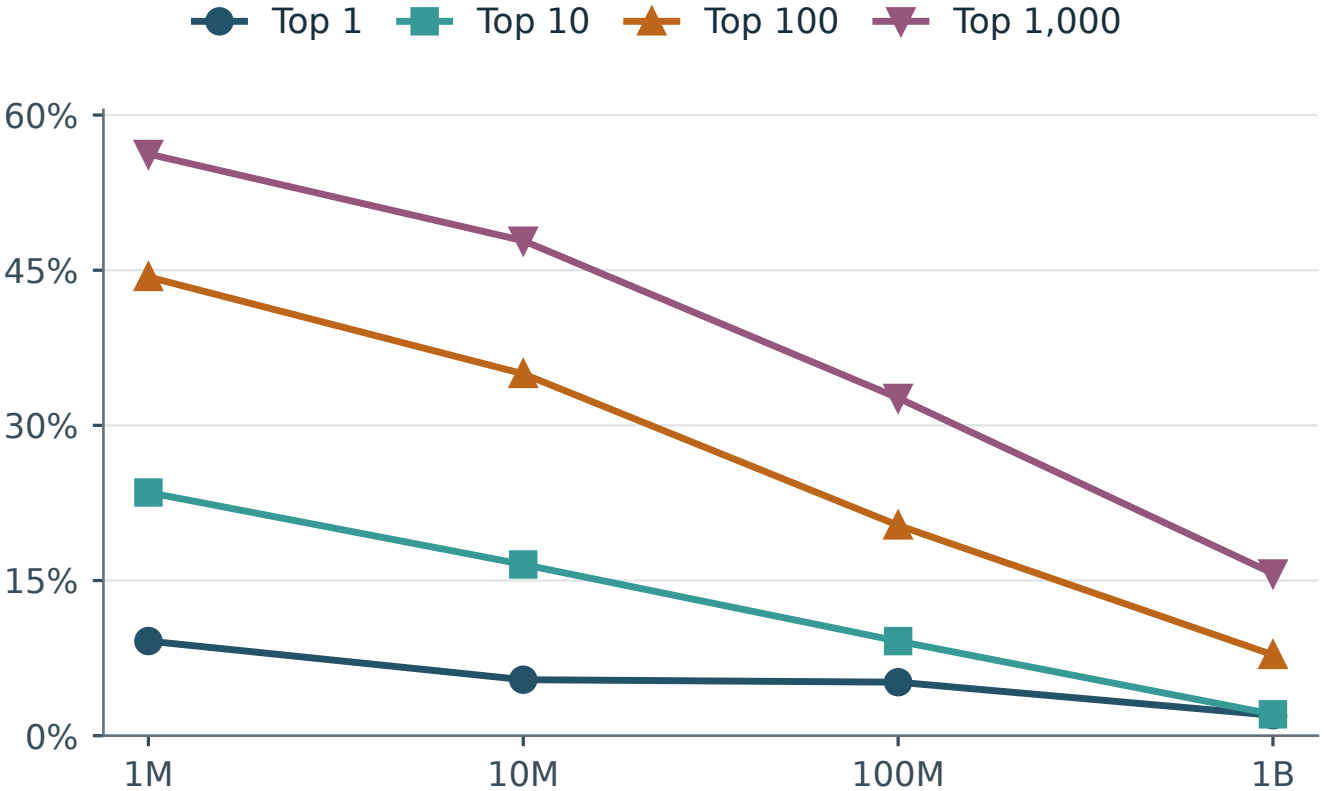
Fraction of the library scored by the fine router at the first list prefix reaching 95% mean reference-ID recall, for four output depths and four library sizes. Values for the common panel are given in Table S1.

The fine router opened 83, 165, 490, and 551 lists for top-1 at the four increasing library sizes. Thus both the population per list and the number of opened lists contribute to the cost, even as the scored fraction decreases. For this panel, the mean exhaustive Tanimoto similarity of the ten nearest neighbors rose from 0.45 to 0.53, 0.62, and 0.70 across the four sizes. Increasing the library brings in closer neighbors, consistent with the addition of molecules to previously explored regions of chemical space. ^12^ These four-size fits describe the measurements on the panel. They combine representative scoring, the recall-dependent number of lists opened, and the cost of scoring their members.

### 5.4 Object Storage

For the cloud case study we read the selected fingerprint blocks on each query, under the memory limit and execution conditions in Section 3.4. The reported speedups are end-to-end comparisons with same-depth exhaustive scans. Both methods include range retrieval, decompression, and scoring. Routed times also include list ranking.

At one billion molecules, the fine router opened 551 lists to recover the exact nearest neighbor for 95 of 100 queries, scoring 1.97% of the library in 5.64 s per search (Table 2). Coarse-32 followed by fine reranking achieved the same recovery in 2.69 s, shortlisting 1,582 lists and opening 452 to score 1.60% of the library. Exhaustive top-1 search averaged 82.94 s.

**Table 2:** Routed and Exhaustive Searches over One Billion Molecules in Amazon S3*^a^*.

| Router | Top 1 |  |  | Top 10 |  |  |
|  | Shortlist → opened | Scored (%) | Time (s) | Shortlist → opened | Scored (%) | Time (s) |
|---|---|---|---|---|---|---|
| Fine summaries | 551 | 1.97 | 5.64 | 578 | 2.07 | 5.81 |
| Coarse 32 | 1,449 | 4.82 | 7.70 | 1,282 | 4.27 | 6.87 |
| Coarse 64 | 702 | 2.35 | 3.86 | 1,356 | 4.50 | 7.27 |
| Medoid | 2,624 | 8.77 | 13.95 | 4,245 | 14.17 | 22.62 |
| Coarse 32 → fine | 1,582 → 452 | 1.60 | 2.69 | 1,582 → 756 | 2.63 | 4.31 |
| Coarse 64 → fine | 1,024 → 577 | 1.99 | 3.31 | 1,582 → 669 | 2.33 | 3.83 |
| Exhaustive scan | All | 100.00 | 82.94 | All | 100.00 | 82.97 |

<sup>*a*</sup>Means over the common panel, with two repetitions per query. Routed settings recovered 95 of 100 exact top-1 identifiers and 950 of 1000 exact top-10 identifiers. The exhaustive rows give 100% recall. For two-stage routers the list counts give the shortlist width followed by the number opened.

Fine routing spent 2.26 s ranking the lists, while the two stages together took 0.12 s for the hybrid. For top-10, the fine router averaged 5.81 s at 95% recall and coarse-64 followed by fine reranking averaged 3.83 s, shortlisting 1,582 lists and opening 669. The corresponding exhaustive scan averaged 82.97 s.

For wider neighborhoods the fraction scored increases (Figure 11). At 95% recall of the top 1000 identifiers, the six routers scored 15.3–30.9% of the billion-molecule library. We also compared the returned and exhaustive Tanimoto scores at corresponding ranks. Among the six routers, the mean shortfall over the top 1000 ranks and 100 queries was 0.00154–0.00170 at their respective 95% operating points. At the top-1 operating points the mean shortfalls were 0.00120–0.00253, and the largest individual shortfall was 0.0816. The Supporting Information reports score shortfalls by depth, library size, and number of lists opened (Section S6 and Figures S7–S8).

**Figure 11:**
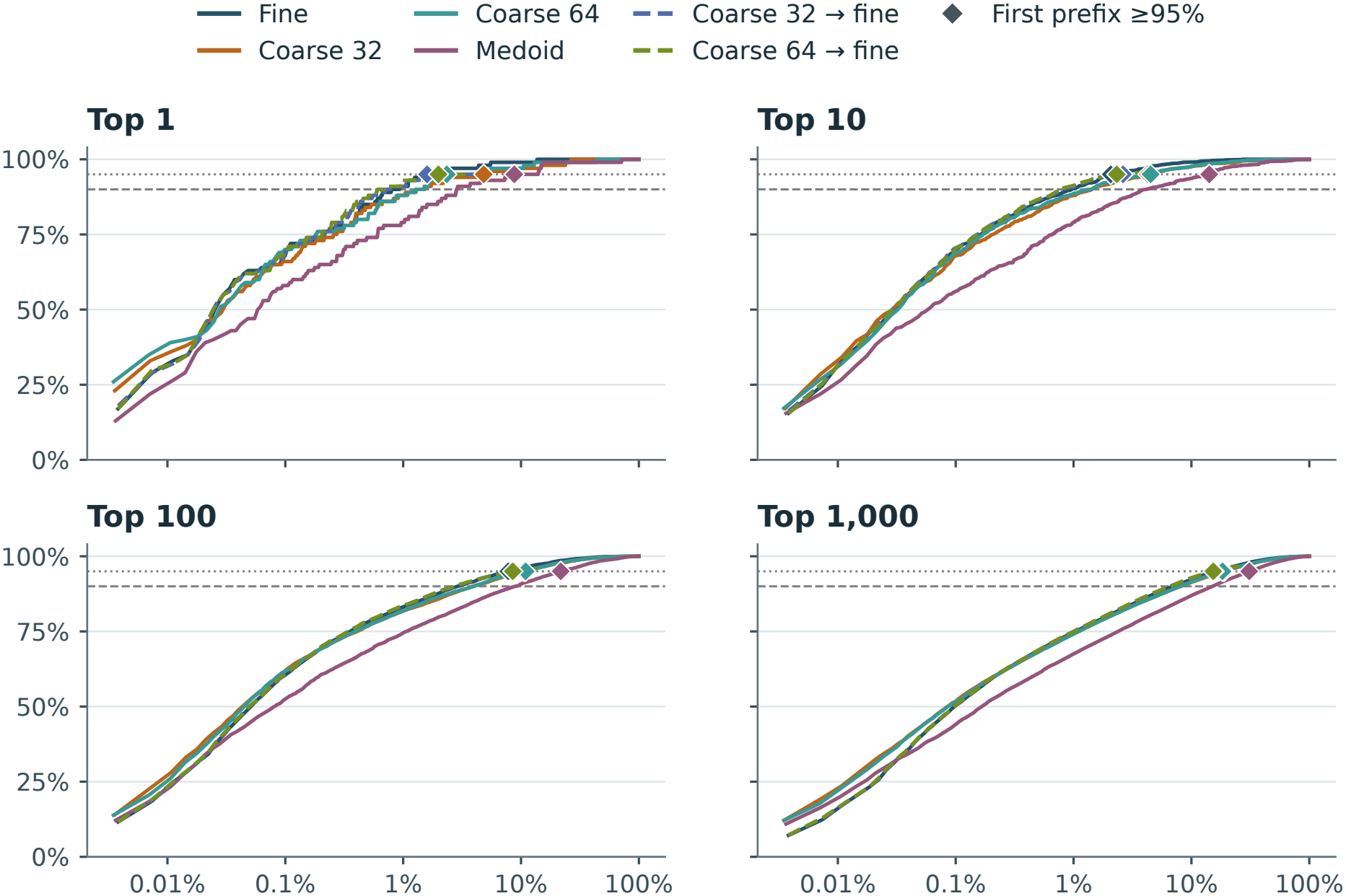
Reference-ID recall as a function of the fraction of the one billion fingerprints scored, for 1, 10, 100, and 1000 neighbors. Horizontal guides mark 90 and 95% recall. Diamonds give the first prefix reaching 95% recall. Each hybrid curve uses the shortlist width calibrated for that router and depth.

The end-to-end results show how the advantage changes with library size (Figure 12 and Table 3). At one million molecules, the coarse-32 then fine top-1 search took 0.14 s versus 0.23 s for exhaustive search, a 1.61-fold speedup. At one billion it was 30.87-fold faster. For the coarse-64 then fine top-10 search, the mean times at one million were both about 0.23 s, while at one billion the routed search was 21.64-fold faster. Over the four sizes, the corresponding log–log slopes were 0.42 and 0.41 for the two routed workloads and approximately 0.85 for the exhaustive controls.

**Figure 12:**
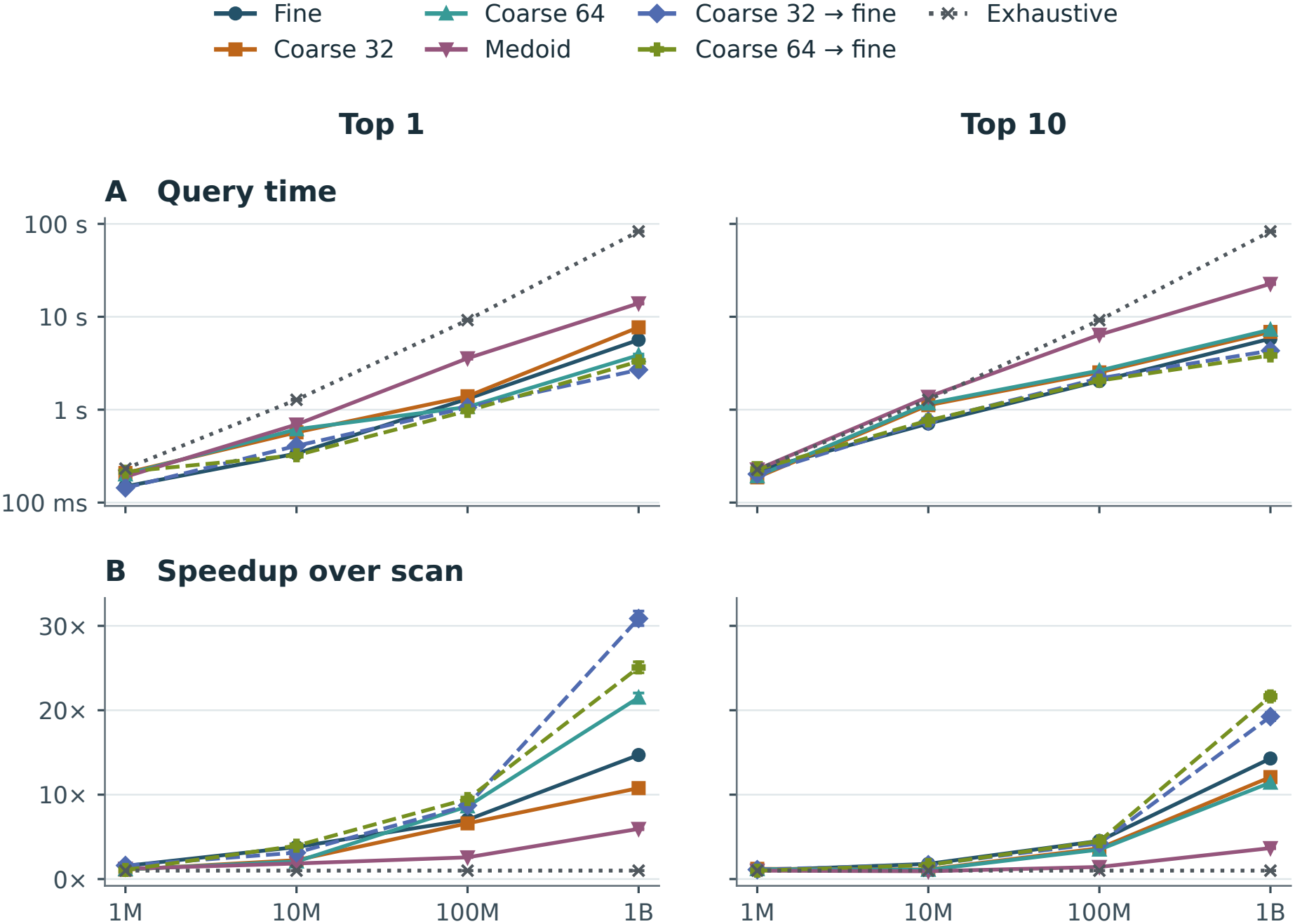
Object-storage case study. (a) Mean end-to-end query time for top-1 and top-10 at the 95% recall operating points and for the corresponding exhaustive scans. (b) Speedup over the same-depth exhaustive scan. Intervals are paired by query. The four sizes are tabulated in Table 3.

**Table 3:** Matched-Recall Query Times across the Four Library Sizes*^a^*.

| Router | Top-1 mean time (s) |  |  |  | Top-10 mean time (s) |  |  |  |
|  | 1M | 10M | 100M | 1B | 1M | 10M | 100M | 1B |
|---|---|---|---|---|---|---|---|---|
| Fine summaries | 0.15 | 0.34 | 1.31 | 5.64 | 0.22 | 0.71 | 2.03 | 5.81 |
| Coarse 32 | 0.21 | 0.57 | 1.39 | 7.70 | 0.19 | 1.12 | 2.52 | 6.87 |
| Coarse 64 | 0.20 | 0.61 | 1.07 | 3.86 | 0.19 | 1.17 | 2.63 | 7.27 |
| Medoid | 0.19 | 0.69 | 3.57 | 13.95 | 0.23 | 1.38 | 6.40 | 22.62 |
| Coarse 32 → fine | 0.14 | 0.41 | 1.06 | 2.69 | 0.20 | 0.75 | 2.18 | 4.31 |
| Coarse 64 → fine | 0.21 | 0.32 | 0.97 | 3.31 | 0.23 | 0.77 | 2.05 | 3.83 |
| Exhaustive scan | 0.23 | 1.28 | 9.20 | 82.94 | 0.23 | 1.28 | 9.19 | 82.97 |

<sup>*a*</sup>Mean end-to-end time for two repetitions per query, in seconds. Each routed setting uses its own list budget at observed 95% mean recall. Each exhaustive scan returns the same number of neighbors as its routed comparison.

### 5.5 Cost

Figure 13 and Table S3 report modeled per-query expenditure and monthly S3 Standard capacity. For one thousand top-1 queries at one billion molecules, coarse-32 followed by fine reranking cost $0.97, comprising $0.790 in EC2 runtime and $0.177 in GET requests before rounding. The fine router cost $1.87 and the exhaustive scan $26.72. For top-10, the corresponding costs for the fastest hybrid (coarse-64 followed by fine reranking), fine routing, and exhaustive search were $1.39, $1.93, and $26.73. The deployed headline hybrid required $1.40 per month of S3 Standard capacity, and fine routing required $1.34 per month. Each amount includes the payload, directories, and routing data for the corresponding deployed layout. The capacity and per-query costs are modeled separately under the assumptions of eq 15.

**Figure 13:**
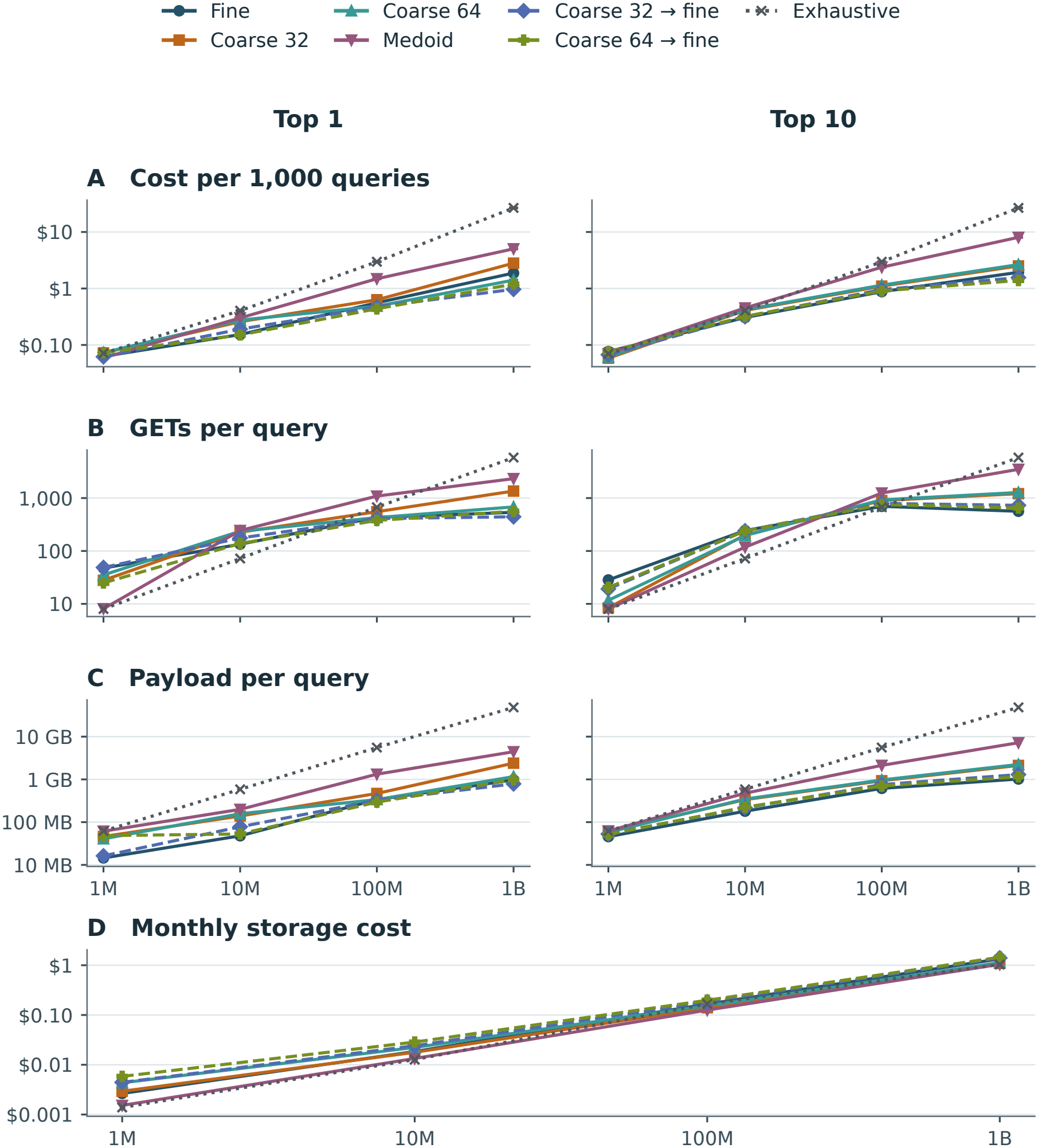
Query cost and I/O across the four Enamine libraries. For top-1 and top-10 searches, panels A–C show modeled cost per thousand queries (eq 15), mean GET requests per query, and mean payload fetched per query. Routed searches use each router’s observed 95% recall setting. Exhaustive scans use the same output depth. Panel D shows the monthly S3 Standard storage cost for each index layout.

The request counts and transfer volumes in Figure 13B,C show how much data each search reads. At one billion molecules, the headline top-1 hybrid used 443 GETs and 787 MB per query on average, compared with 5,829 GETs and 48.33 GB for the exhaustive scan. Routing reduced the number of storage requests by 13.2-fold and the volume transferred by 61.4-fold. At one million molecules, the same hybrid used about 49 GETs versus eight for the scan, while transferring 16.27 MB versus 62.10 MB. For top-10 at one billion, coarse-64 followed by fine reranking was faster than fine routing even though it transferred more (1,149 versus 1,021 MB). Both the time spent ranking the lists and the cost of reading them affect the total time. The Supporting Information reports the I/O counts and resource measurements (Table S2).

At the measured compression density, the molecular records alone would occupy 0.48 TB at ten billion molecules, 4.8 TB at one hundred billion, and 48 TB at one trillion. Table S12 in Section S8 of the Supporting Information projects the full index size, top-1 query time, speedup, and cost for a single growing index targeting 95% recall.

### 5.6 Limitations

The value of routing depends on how many neighbors are needed and at what recall. At one billion molecules in the single-thread benchmark, the gain over the common exhaustive scan narrows for deeper neighborhoods and at high recall. At one million molecules, the cloud top-10 scan and the faster routed settings have similar times. An exhaustive engine or a proven bound on the skipped lists is needed to guarantee that threshold retrieval finds every molecule above the cutoff.^8^ The bblean threshold option applies to scored candidates.

The panel was used both to choose the list budgets and to measure them. One query changes recall@1 by one percentage point, and an independent panel is needed to test how the selected budgets generalize. Our billion-molecule exhaustive controls were internal readers. A comparison with an external out-of-core engine such as chemfp’s shardsearch would require the same fingerprints and hardware, and separate measurements of serial-query latency and batch throughput.^19,20^ Earlier small-library engine comparisons are given in Section S3 of the Supporting Information.

The results also depend on the cluster populations and the quality of the lists. In earlier small-scale tests, lists built directly by mini-batch *k*-means^59^ recovered more neighbors for the same budget than the reused fine clusters. A poorly chosen BitBIRCH threshold can also put most of a library into one cluster. Checking the populations before building the index can identify such cases, and BitBIRCH refinement can be used if necessary.^27^ Reuse is most attractive when a clustering is already available and the library is too large to repartition in memory.

## 6 Conclusions

We have shown that the clusters that are routinely calculated to organize ultra-large libraries can also be used to search them. The key components of this pipeline are the BitBIRCH-Lean clustering, a coarsening step that assembles the resulting clusters into ∼√*N* lists with balanced populations, and the routers that rank these lists without reading their members. The clustering is critical to make the approach practical, since it can partition one billion molecules in less than four hours on a single machine. The coarsening, on the other hand, guarantees that the cost of opening a list is bounded, which is not the case for the very uneven populations of the original clusters. Finally, the summaries follow directly from the iSIM formalism behind the BitBIRCH bit features, since the column-wise sums of the fingerprints are all that we need to estimate how similar the best member of a group of molecules can be to a query.

The comparison of the routers showed that the summaries matter as much as the lists. A single medoid is inexpensive to score and can be fast at low recall, but requires opening more lists near 95% recall. The fine router is selective, at the cost of scoring millions of summaries at the largest size. The sublinear coarse router limits the representatives per list and provides a useful balance in the single-thread benchmark. In the billion-molecule object-storage case study, coarse-32 followed by fine reranking recovered 95 of 100 exact nearest neighbors in 2.69 s per query, versus 82.94 s for the exhaustive top-1 search, at a modeled $0.97 per thousand queries. The same study exposes the tradeoff for broader neighborhoods. Higher output depths require more lists, with a larger fraction of the library scored.

Future work will test retrieval-specific lists and validate the selected budgets on independent query panels. The BitBIRCH tree also offers a starting point for hierarchical routing at larger scales.

## Data and Software Availability

The open-source BitBIRCH-Lean repository is at https://github.com/mqcomplab/bblean. The single-thread benchmark used the native bblean.ivf implementation at revision e566615. The Supporting Information identifies the panel, library versions, fingerprint settings, and construction parameters. The cloud engine and benchmark records are maintained by the authors. Access to the Enamine REAL structures, derived fingerprints, and indexes is governed by the provider’s terms. Authorized users can regenerate the fingerprints and indexes from the documented source selection and ordering.

## Supporting Information Available

Enamine library and query-panel definitions, calibrated list budgets, and additional cloud recovery, I/O, and cost results. Complete single-thread router benchmarks and earlier small-scale comparisons. Index files, construction records, pseudocode, and command options. Rank-matched Tanimoto score comparisons, native local-storage timings, and storage controls (PDF).

## Notes

The authors declare the following competing financial interest(s): M.L. is the Chief Technology Officer and a co-founder of Deep MedChem. The other authors declare no competing financial interest.

## Acknowledgement

We thank Kenneth Lopez Perez for discussions about clustering quality and refinement.

## TOC Graphic

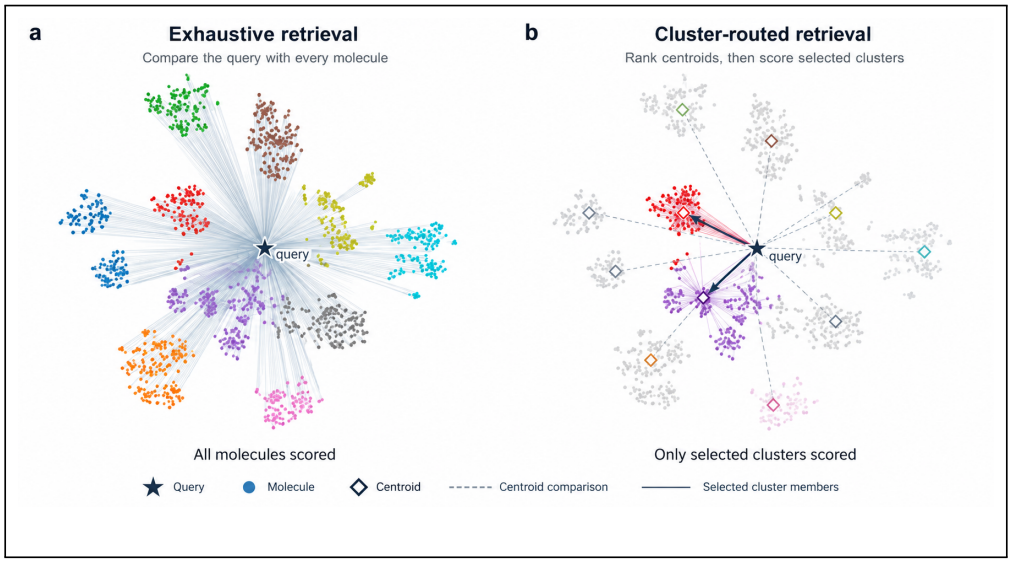

