## Supplementary Information for "Searching a Billion Molecules for a Dollar per Thousand Queries: BitBIRCH Clusters as a Similarity Search Index"

E-mail: miroslav.lzicar@deepmedchem.com; quintana@chem.ufl.edu


#### Contents


**S1 Additional Results of the Object-Storage Case Study** **S-3**

- S1.1 Shared Query Panel and Calibration . . . S-3
- S1.2 Requests, Bytes, and Costs . . . S-5

**S2 Complete Router Benchmarks** **S-7**

**S3 Earlier Small-Scale Comparisons** **S-13**

- S3.1 Direct Construction of the Lists vs Reusing the Clusters . . . S-13
- S3.2 Routing vs Exact Engines in Memory . . . S-13

**S4 Files of a bblean Index and of the Object-Storage Pipeline** **S-15**

- S4.1 The bblean Index . . . S-15
- S4.2 The Object-Storage Pipeline . . . S-16

**S5 Construction Record of the Billion-Molecule Index** **S-18**

- S5.1 Parameters . . . S-18
- S5.2 Verifications . . . S-19

**S6 Returned Fingerprint Scores, Native Search, and Index Builds** **S-21**

- S6.1 Similarity of Retrieved Neighbors . . . S-21
- S6.2 Native Search on Local NVMe . . . S-21
- S6.3 Construction with Shared Fine Memberships . . . S-26
- S6.4 Additional S3 Comparisons . . . S-26

**S7 Index Construction, Routing, and Command Reference** **S-30**

- S7.1 Algorithms . . . S-30
- S7.2 Billion-Molecule Build Record . . . S-32
- S7.3 Running the Native IVF Commands . . . S-33

**S8 Projected Top-1 Search beyond One Billion Molecules** **S-35**

**References** **S-35**

### S1 Additional Results of the Object-Storage Case Study

#### S1.1 Shared Query Panel and Calibration

The University of Florida (UF) and Amazon S3 benchmarks used the same ordered panel of 100 Enamine REAL queries for all four library sizes (Table S7). The query molecules were sampled outside the indexed billion. The accompanying `enamine-100-query-panel.csv` records each zero-based query ID, source molecule ID, SMILES, and SHA-256 of the packed query fingerprint. Fingerprints are 2048-bit Morgan radius-2 fingerprints (ECFP4), generated with RDKit 2026.09.1 without chirality and packed into 256 bytes. The SHA-256 of the concatenated query bytes in panel order is

`263af972119d3666e64c65490dd3e0c77ea2e74e986d7bdeceac43ee071200d0`.

For each library, the two implementations used the same exhaustive top-1000 identifiers and Tanimoto scores for each query. The S3 reference excludes fingerprints identical to the query and sorts by decreasing similarity, with increasing archive identifier breaking ties. UF rebuilt its own lists and checked membership across its router arms. Shared queries and reference answers allow comparison even when the two implementations use different partitions and probe counts.

For each S3 library, router, and depth $k$, we checked the integer prefixes of the ranked lists and selected the smallest number of opened lists that recovered at least 95% of the $100k$ reference identifiers. For two-stage routing, we first chose the smallest tested shortlist width that attained the target, scoring all lists with the coarse router and reranking only the shortlisted lists by fine-summary score. The final number opened is the prefix length after reranking. We used the same panel to calibrate the budgets and to measure recall, so the 95% results refer to this panel. Exact ranking replay provides the work curves at $k = 1$, 10, 100, and 1000. Dedicated S3 wall-clock comparisons use $k = 1$ and 10. Table S1 summarizes the fraction scored and Figure S1 also marks the 109-list comparison.

Table S1: Percentage of the Library Scored by Fine Routing at 95% Observed Recall

| Library | Top 1 | Top 10 | Top 100 | Top 1,000 |
|---|---|---|---|---|
| 1M | 9.15 | 23.51 | 44.35 | 56.24 |
| 10M | 5.41 | 16.55 | 34.98 | 47.85 |
| 100M | 5.17 | 9.14 | 20.33 | 32.65 |
| 1B | 1.97 | 2.07 | 7.81 | 15.68 |

Each entry uses the smallest integer list budget reaching the target on the common 100-query panel. Work is the mean fraction of library fingerprints in the selected lists. The $k = 100$ and 1000 entries are from ranking replay.

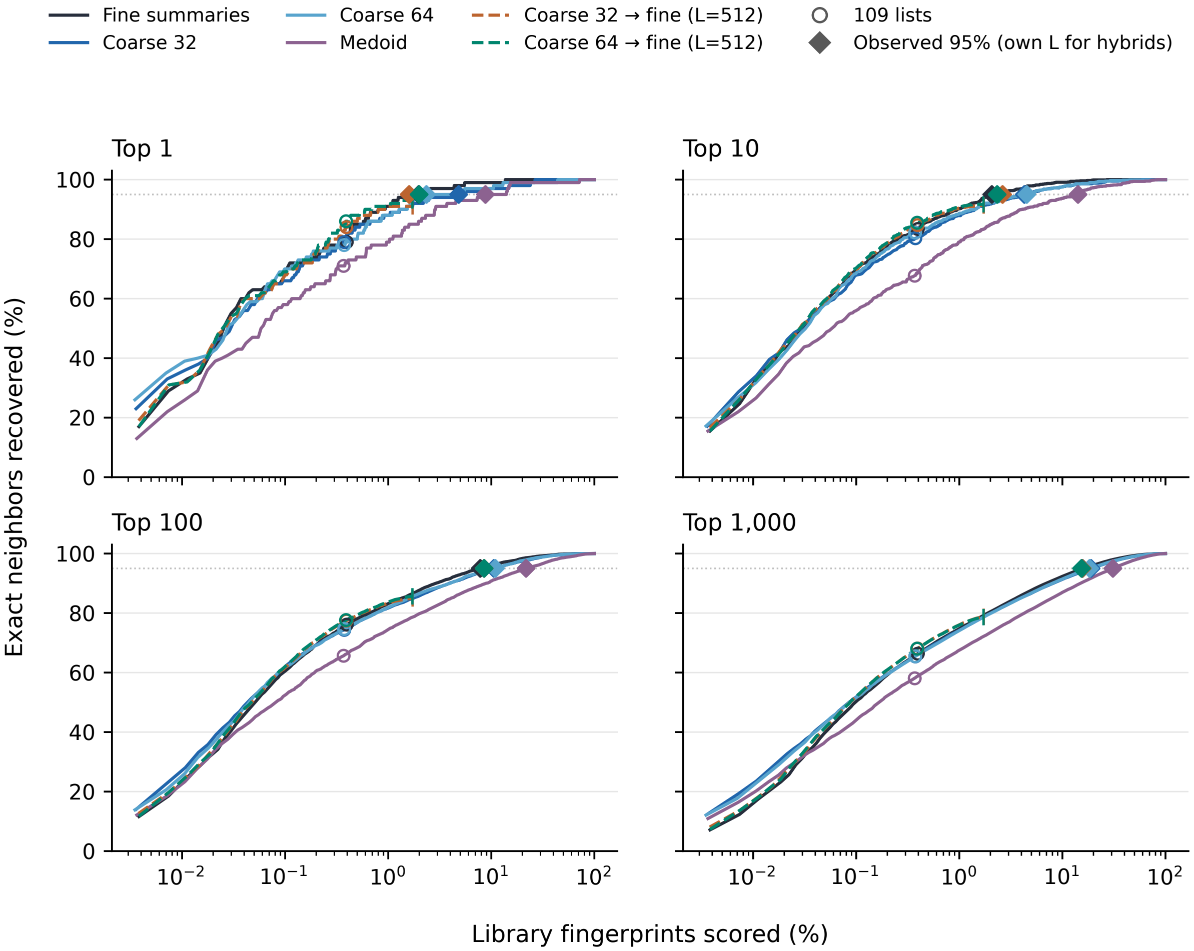


Figure S1: Recall versus the percentage of fingerprints scored for the billion-molecule library at four retrieval depths. The horizontal guide marks 95% recall. Markers distinguish the common 109-list budget and the router-specific observed-95% settings. The hybrid curves use a fixed shortlist width of 512, and their observed-95% markers use the separately calibrated shortlist width for the corresponding router and depth.

#### S1.2 Requests, Bytes, and Costs

S3 timing used serial, cold-client searches on matched EC2 `r7i.4xlarge` instances in US East (N. Virginia), with two executions per query and depth. The audited series contains 25,200 accepted timings across 126 cells. Each query's routed searches and exhaustive control ran on the same host. We average repeats within a query and resample queries for paired uncertainty. The measured S3 wall time includes routing, range requests, decoding, and exact scoring. At one billion molecules, the coarse-32 then fine top-1 search at 95% observed recall used 442.82 GETs and 786.82 MB of response bodies per query, compared with 5829 GETs and 48,334.93 MB for the exhaustive control. The top-10 hybrid with coarse-64 transferred more than fine routing at the same recall but finished sooner. HTTP GETs can span several compressed blocks. Device reads in Table S4 count operating-system I/O separately.

Table S2: Mean S3 GET Requests and Response-Body MB per Query at One Billion Molecules

| Router | Top 1 | | Top 10 | |
| --- | --- | --- | --- | --- |
| | GETs/query | Body MB/query | GETs/query | Body MB/query |
| Fine summaries | 537.16 | 973.39 | 562.51 | 1,020.55 |
| Coarse 32 | 1,356.16 | 2,396.68 | 1,209.72 | 2,120.55 |
| Coarse 64 | 680.21 | 1,159.79 | 1,275.71 | 2,236.55 |
| Medoid | 2,329.66 | 4,435.53 | 3,492.10 | 7,210.65 |
| Coarse 32 → fine | 442.82 | 786.82 | 730.11 | 1,297.88 |
| Coarse 64 → fine | 562.12 | 983.54 | 648.61 | 1,149.04 |
| Exhaustive scan | 5,829.00 | 48,334.93 | 5,829.00 | 48,334.93 |

The routed rows use their own observed-95% settings. Exhaustive rows recover 100% of the reference identifiers. Request counts include attempts recorded by the worker. Response sizes use decimal MB.

Table S3: Index Capacity, Monthly Storage, and Modeled S3 Query Cost at One Billion Molecules

| Router | Index | S3 storage | Top 1 (USD/1,000) | | | Top 10 (USD/1,000) | | |
|---|---|---|---|---|---|---|---|---|
| | GiB | USD/month | Compute | GETs | Total | Compute | GETs | Total |
| Fine summaries | 58.42 | 1.344 | 1.659 | 0.215 | 1.874 | 1.708 | 0.225 | 1.933 |
| Coarse 32 | 47.26 | 1.087 | 2.263 | 0.542 | 2.805 | 2.019 | 0.484 | 2.503 |
| Coarse 64 | 49.20 | 1.132 | 1.134 | 0.272 | 1.406 | 2.136 | 0.510 | 2.646 |
| Medoid | 45.32 | 1.042 | 4.102 | 0.932 | 5.034 | 6.652 | 1.397 | 8.048 |
| Coarse 32 → fine | 60.96 | 1.402 | 0.790 | 0.177 | 0.967 | 1.267 | 0.292 | 1.559 |
| Coarse 64 → fine | 62.90 | 1.447 | 0.973 | 0.225 | 1.198 | 1.127 | 0.259 | 1.387 |
| Exhaustive scan | 45.02 | 1.036 | 24.385 | 2.332 | 26.716 | 24.394 | 2.332 | 26.725 |

Compute is normalized to the US East (N. Virginia) On-Demand rate for `r7i.4xlarge`. The GET component uses the S3 Standard GET rate. The cost model uses the AWS price snapshot retrieved on December 1, 2026, effective November 1, 2026. Rates and exclusions are given in the main text. Monthly capacity is modeled separately for each deployed layout using its payload, directory, and any required routing data.

Table S4: Earlier gp3 Direct-I/O Controls for Ten-Neighbor Searches[a]

| Library | Lists | Recall (%) | Time (s) | Device reads | MB read | IOPS |
|---|---|---|---|---|---|---|
| 1 million | 1 | 27.5 | 0.01 | 1 | 0.1 | 97 |
| 1 million | 64 | 77.5 | 0.04 | 60 | 10.3 | 1,454 |
| 1 million | all | 100.0 | 0.12 | 242 | 62.1 | 1,944 |
| 10 million | 1 | 12.5 | 0.03 | 2 | 0.2 | 47 |
| 10 million | 64 | 65.0 | 0.08 | 88 | 15.8 | 1,163 |
| 10 million | all | 100.0 | 0.93 | 2,278 | 586.0 | 2,456 |
| 100 million | 1 | 2.5 | 0.24 | 3 | 0.6 | 13 |
| 100 million | 64 | 72.5 | 0.32 | 192 | 41.1 | 594 |
| 100 million | all | 100.0 | 10.4 | 21,478 | 5,554.7 | 2,057 |
| 1 billion | 1 | 7.5 | 2.2 | 6 | 1.5 | 3 |
| 1 billion | 64 | 77.5 | 2.4 | 468 | 113.9 | 195 |
| 1 billion | all | 100.0 | 92.1 | 187,012 | 48,358.8 | 2,030 |

[a] This earlier control used four queries and one repetition, with `O_DIRECT` on a gp3 volume provisioned for 3000 IOPS and 500 MiB/s. Device read operations are divided by query wall time. These fixed budgets illustrate the device access pattern. The matched-list December NVMe comparison is described in Section S6.

### S2 Complete Router Benchmarks

Figures S2–S6 extend the UF experiments to include both coarse summary limits, $M = 32$ and $M = 64$ summaries per list. These are single-thread timings with a warm local page cache. The UF exhaustive runner returns the top 1000 and supplies the shared scan wall time for all four reported depths. Queries per second is the reciprocal of mean serial wall time. Recall in these plots is estimated from the selected lists that contain exact reference IDs. The 32-summary variant uses less routing memory, which may be useful when the routing representation limits available memory.

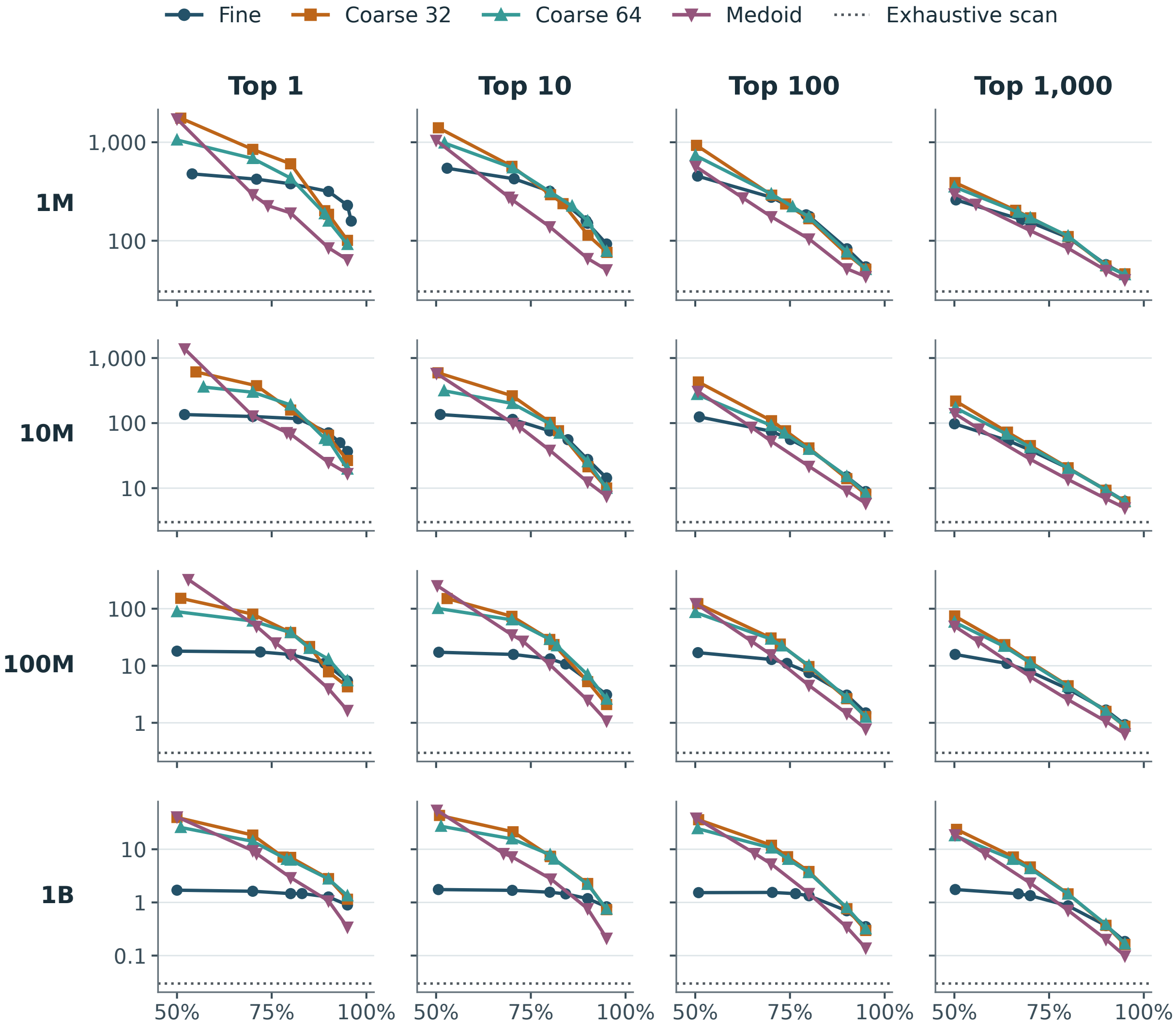


Figure S2: Single-thread queries per second (QPS) versus mean reference-ID recall for four routers. Rows give the library size and columns give the number of neighbors requested. Recall is reference-ID coverage of the selected lists. The dotted line gives the reciprocal mean time of the common exhaustive top-1000 scan.

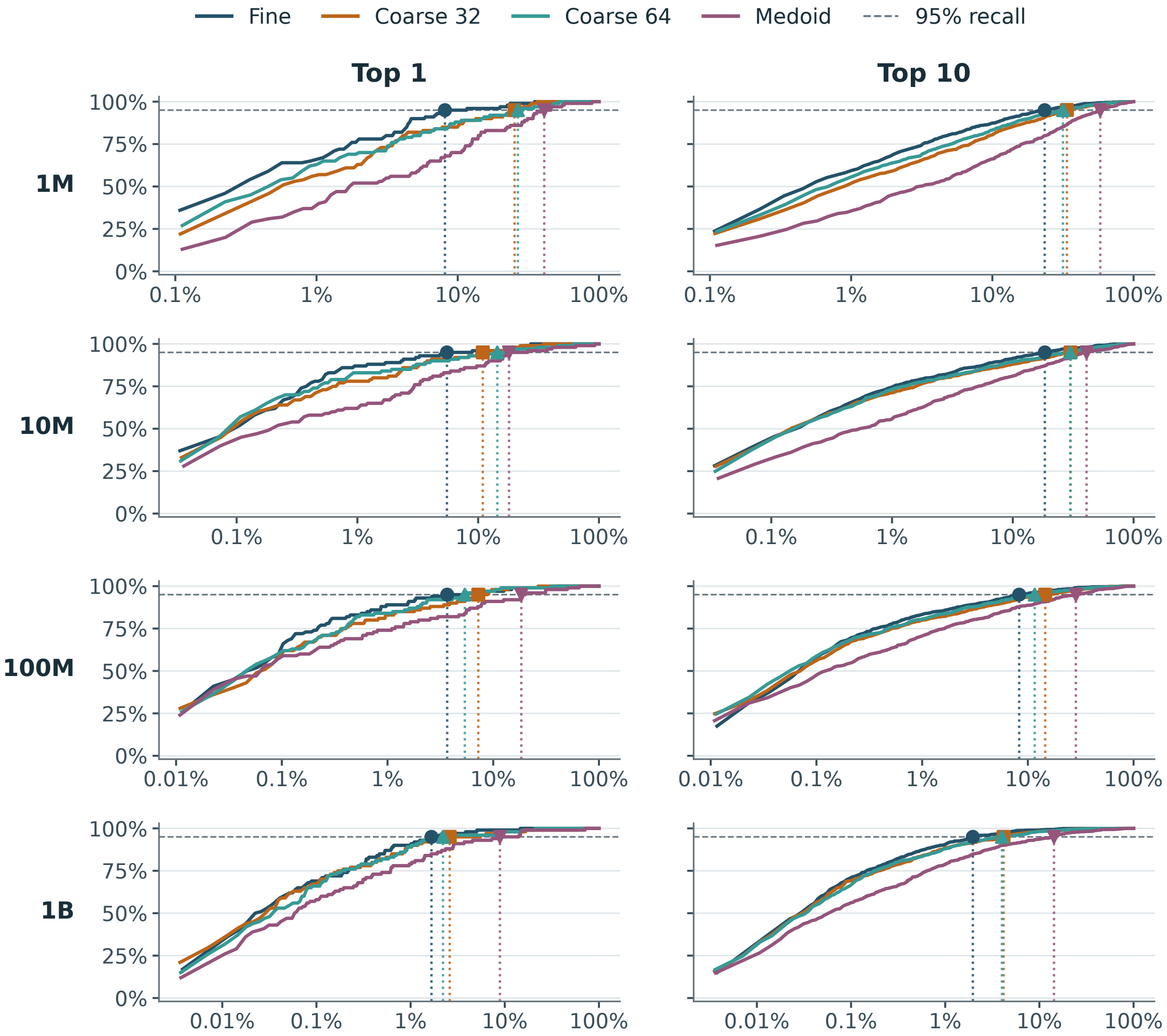


Figure S3: Mean reference-ID recall versus the mean fraction of the library scored for the nearest neighbor (left) and the ten nearest neighbors (right). Rows give the library size. Markers show the first list prefix reaching at least 95% recall. Dotted vertical guides indicate the fraction scored at that point. Recall is reference-ID coverage of the selected lists.

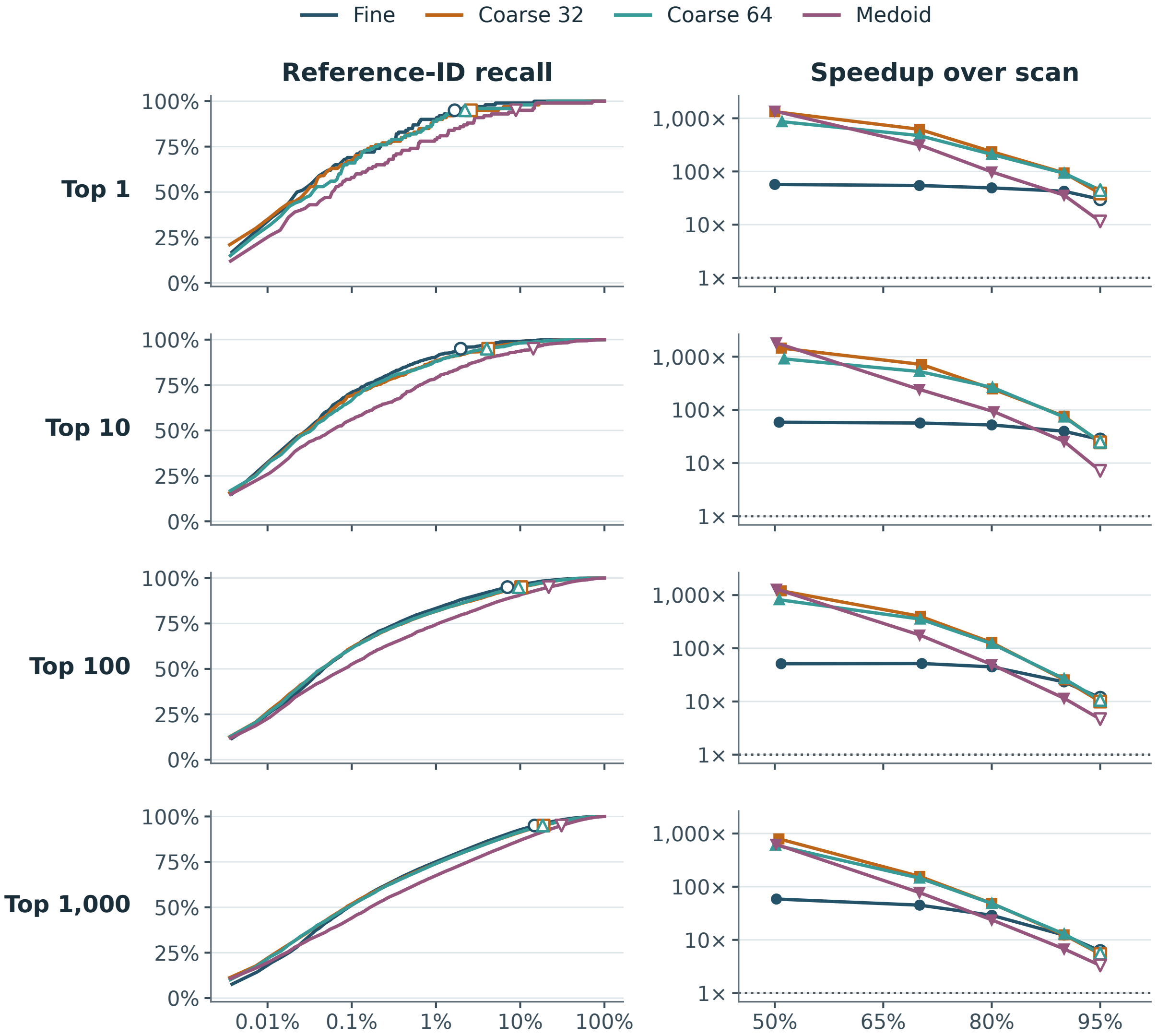


Figure S4: Single-thread search of one billion molecules. Left panels show mean reference-ID recall versus the mean fraction of the library scored. Right panels show speedup over the common exhaustive top-1000 scan versus mean reference-ID recall. Rows give the number of neighbors requested. Open markers indicate the 95% recall operating points.

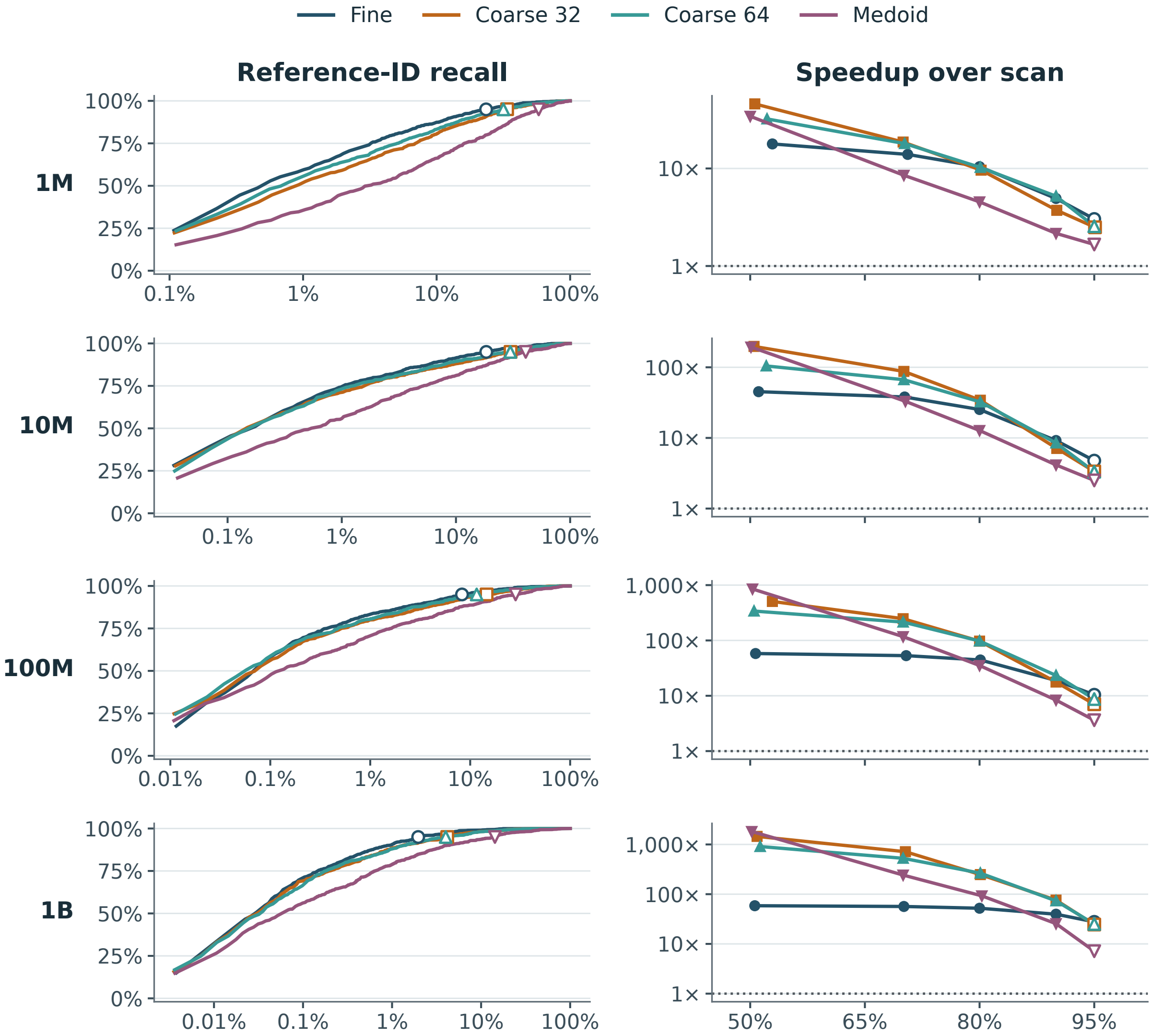


Figure S5: Single-thread ten-neighbor retrieval across the four library sizes. Left panels show mean reference-ID recall versus the mean fraction of the library scored. Right panels show speedup over the common exhaustive top-1000 scan versus mean reference-ID recall. Open markers indicate the 95% recall operating points.

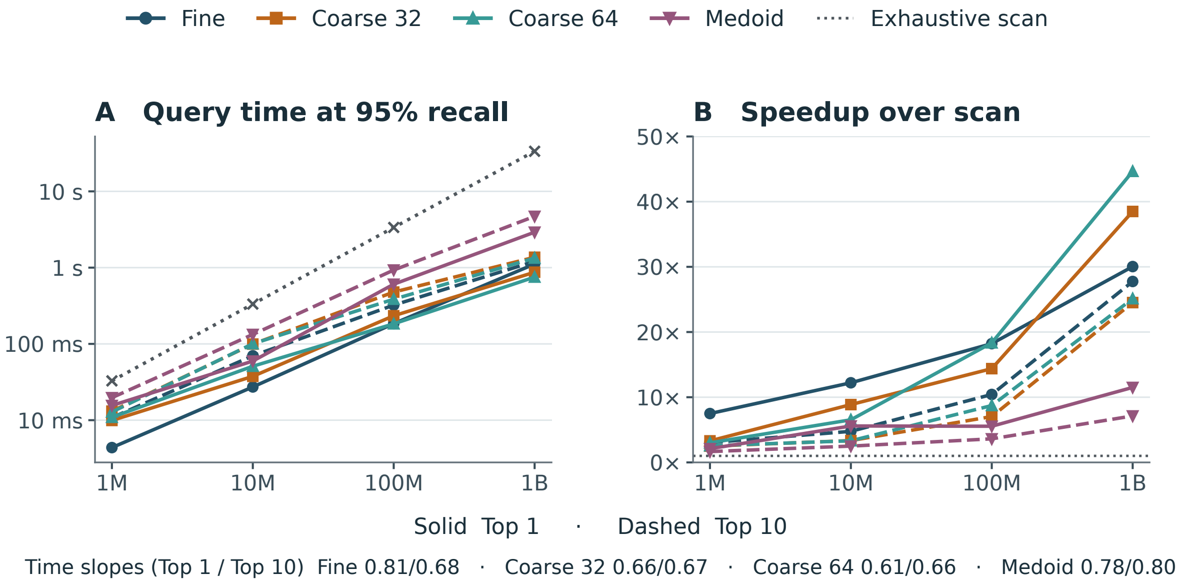


Figure S6: (a) Single-thread query times at 95% mean recall for 1 (solid) and 10 (dashed) neighbors and the four routers, compared with the shared top-1000 scan. The slopes correspond to log–log fits over the four library sizes. (b) The same measurements presented as speedups.

### S3 Earlier Small-Scale Comparisons

These earlier tests used different fingerprints, libraries, and query panels. They provide context for the limitations discussed in the main text.

#### S3.1 Direct Construction of the Lists vs Reusing the Clusters

For a set of $\sim$100,000 distinct structures and 500 held-out queries, we built 128 search lists in two different ways: directly, with a mini-batch $k$-means over the fingerprints,[S1,S2] or by combining fine BitBIRCH clusters with a population-weighted $k$-means. We considered seven different objectives: binary Morgan,[S3] topological torsion,[S4] atom-pair,[S5] and RDKit pattern fingerprints,[S6] and three variants with counts, each of them with its own exact reference for the ten nearest neighbors. With a budget of 10% of the library, the direct construction recovered 68–96% of the neighbors, compared to 62–91% when reusing the clusters, and it had the higher mean recall in all 42 partial-budget comparisons over three initializations. Keeping the feature counts in the summaries (instead of just their presence) improved the recall of the count-based objectives by four to nine points. We should also note that the results for the pattern fingerprints were obtained after correcting the similarity threshold: the one that we had initially inherited from the other representations placed the entire library in a single cluster. For count fingerprints, Dalke has also investigated superimposed binary coding for approximate multiset Tanimoto search.[S7]

#### S3.2 Routing vs Exact Engines in Memory

For one million distinct structures and 200 held-out queries (single-threaded, on an AMD Ryzen 9 7900X3D), we tested an integration that converts each query once and then calls the native FPSim2 0.7.4 kernel[S8] inside the selected lists. This recovered 95% of the ten nearest Morgan neighbors in 7 ms, compared to 14 ms for the exact call. The 50,000-molecule exact controls in this environment used chemfp 5.1. Repeated calls through the public API took

24 ms for the same recall, so the reduction in the number of candidates was offset by the overhead of the repeated calls. For pattern fingerprints, the routing reached 98% recall in ~1 ms, compared to 13 ms for the exact search. The chemfp test used 2,474,590 2048-bit, radius-2 Morgan fingerprints from ChEMBL 35.[S9,S10] ChEMBL distributed fingerprints generated with RDKit 2022.09.4 in Dalke's FPS format.[S11,S12] Andrew Dalke Scientific AB provided the corresponding FPB file (`chembl_35.fpb.gz`).[S13] Searching the routed lists with chemfp[S14] recovered 90% of the neighbors in 9 ms, and 95% of them in 16 ms, compared with 15 ms for the exact chemfp search.

### S4 Files of a bblean Index and of the Object-Storage Pipeline

#### S4.1 The bblean Index

Table S5 lists the files that the clustering commands (`bb run`, `bb multiround`) and `bb build-idx` write, and that `bb query-idx` reads (Section 4 of the main text). All the arrays are NumPy `.npy` files, and all of them, except the small offset arrays, are memory-mapped when an index is opened. The prefix `global-cluster-` of the index files is omitted in the table.

Table S5: Files of a bblean Clustering Directory and Index Directory

| file | shape, type | contents |
| --- | --- | --- |
| *clustering directory* (Step 2) | | |
| `cluster-idxs.npy` | $N$, int64 | indices of the members of all the fine clusters, concatenated |
| `cluster-offsets.npy` | $K + 1$, int64 | members of cluster $i$ are entries $[o_i, o_{i+1})$ of the previous array |
| `cluster-centroids-packed.npy` | $K \times q/8$, uint8 | packed BitBIRCH centroids |
| `input-fps/`, `input-smiles/` | links | the inputs of the run, found by `bb build-idx` |
| *index directory* `build-idx-<hash>/` (Step 3) | | |
| `build-idx-config.json` | | every parameter that affects the index; its SHA-256 names the directory |
| `offsets.npy` | $L + 1$, int64 | list $j$ is rows $[o_j, o_{j+1})$ of the stored fingerprints |
| `idxs.npy` | $N$, int64 | original index of every stored row |
| `fps-packed.npy` | $N \times q/8$, uint8 | packed fingerprints, in list order (`--no-compact-index`) |
| `fps-gaps.npy`, `fps-gap-escapes.npy` | uint8, uint16 | gaps between the *on* bits (eq 13 of the main text) and the gaps above 255 |
| `fps-popcounts.npy` | $N$, uint16 | number of *on* bits of every stored row |
| `fps-gap-offsets.npy`, `fps-gap-escape-offsets.npy` | $L + 1$, int64 | position of each list in the two previous arrays |
| `centrals-packed.npy` | $L \times q/8$, uint8 | medoid of every list (medoid router) |
| `summary-bit-freqs.npy` | $q \times S$, uint8 | quantized bit frequencies, $\mathrm{round}(255 f_{ub})$ (summary routers) |
| `summary-sizes.npy`, `summary-mean-popcounts.npy` | $S$; int64, float32 | $n_u$ and $\bar{p}_u$ of every summary |
| `summary-offsets.npy` | $L + 1$, int64 | summaries of list $j$ are $[o_j, o_{j+1})$ |
| `smiles.npy`, `smiles-offsets.npy` | uint8; $N + 1$, int64 | UTF-8 bytes of the SMILES, in the original order, and their offsets |
| `timings.json`, `monitor-rss.csv` | | construction time and sampled memory |

#### S4.2 The Object-Storage Pipeline

Table S6 lists the script, inputs, and outputs of every stage of the object-storage engine used in the case study (Section 4 of the main text). The construction scripts are located in `src/experiments/construction/` of the repository associated with this work, and their folders are created next to them (the “full” sub-folders are replaced by “pilot” ones when the `--pilot` option is used). The builder of the search layouts and the search workers are in `src/experiments/ws/`.

Table S6: Scripts, Inputs, and Outputs of the Object-Storage Pipeline

| stage | script | reads | writes |
| --- | --- | --- | --- |
| fingerprints | `prepare.py` (or any tool producing packed fingerprints) | SMILES or existing fingerprints | `inputs/part_NNN.npy`, with a `.json` file (rows, first identifier, checksum) for each part |
| fine clustering | `run_multiround_streaming.py` | `inputs/` | `run/final/000/clusters.pkl`, `run/final/000/cluster-centroids-packed.pkl`, `run/complete.json` |
| coarsening | `coarsen_v2.py` | `run/final/000/`, `inputs/` | `coarse_20261028/full/`: `units/`, `seeds.npy`, `assignments.bin`, `list_sizes.npy`, `labels.npy`, `complete.json` |
| contiguous payload | `build_index.py` | `inputs/`, labels and list sizes | `index_20261028/full/`: `payload.bin`, `offsets.npy`, `majorities.npy`, `routing.npz` |
| fine storage | `build_fine_storage.py` | payload, units, and assignments | `fine_storage_20261029/full/`: `shards/NNNNN/data.bin`, `directory.npz` |
| search layouts and summaries | `ws/scaling/build_stream.py` | `directory.npz` and the shards (local or S3) | `selective/` and `full/` (`data.bin`, `blocks.npz`, `units.npz`), `sparse/`, `coarse.npy`, `rows.npy` |
| exact references | `evaluate_index.py` | `inputs/`, queries | identifiers and similarities of the exact neighbors of every query |
| calibration | `ws/scaling/run_scale.py--curves` | `sparse/`, exact references | `curve-N.json` (calibrated budgets), `curve-N.npz` (ranks) |
| search | `ws/scaling/run_scale.py`, `ws/top1/run_top1.py` | `selective/` or `full/` directories, `sparse/`, `data.bin` objects in S3 | one `cell-*.json` (timings and resources) and one `answers-*.npz` (neighbors) per configuration |

A few additional remarks about the organization of the code:

- The timed search retrieves payload ranges from the selective or exhaustive `data.bin` object. Block directories and the router's representations are staged locally before timed queries begin.

- The import path of the search modules is set with `src/worker_paths.py`. The `CSSLAB_DATA`, `CSSLAB_SEALED`, `ROUTING_ROOT`, and `SIO_LAYOUTS` environment variables select the data roots of their respective modules; the remaining locations (including the bucket and key prefixes) are defined at the top of `ws/scaling/run_scale.py`.

- The libraries with one, ten, and one hundred million molecules were indexed with in-memory versions of the last construction stage (`ws/routing/src/build_split.py` and `ws/routing/src/build_sparse.py`). The streamed builder used for one billion molecules follows the same procedure, and `ws/scaling/gate_1m.py` verifies, for one million molecules, that both routes produce the same fingerprints, identifiers, summaries, and routing scores.

- The December S3 timing workers used a 32 GiB memory limit. Complete paired query groups were accepted after the two repetitions and the exhaustive references were verified.

### S5 Construction Record of the Billion-Molecule Index

#### S5.1 Parameters

- *Fingerprints.* $10^9$ records sampled with per-shard quotas and without replacement from an archived Enamine REAL collection of 9,557,693,455 structures in 97,764 gzip-compressed shards. We verified the archive inventory on 26 October 2026. RDKit 2026.09.1, Morgan fingerprints of radius 2, 2048 bits, no chirality, packed into 256 bytes. Each stored record is a 64-bit identifier followed by the fingerprint.

- *Fine clustering.* BitBIRCH-Lean, multi-round, threshold of 0.30, branching factor of 3500, diameter criterion with full refinement for the initial round, tolerance-diameter criterion (tolerance of 0.05) for the refinement and the merges, four intermediate merging rounds (groups of 10 trees) and a final merge, with twelve initial and four merging workers. Result: 3,550,989 clusters, with populations between 1 and 101,049 (mean of 281.6, median of 86, $95^{\text{th}}$ percentile of 1,122).

- *Coarsening.* $L = 31{,}623$ lists; unit capacity of 31,623; list populations between 15,811 and 47,434; seeds selected among the $4L$ most populated units. The 106 clusters above the unit capacity were split, resulting in 3,551,104 units. No unit had to be divided among lists. Final populations: mean of 31,622.6, median of 30,122, $95^{\text{th}}$ percentile of 47,434.

- *Search layouts.* Selective layout with blocks of $\sim$256 KiB and exhaustive layout with blocks of $\sim$1 MiB (before compression), both with separate Zstandard (level 1) streams for the fingerprints, the 32-bit identifiers, and the 16-bit popcounts.

- *Routing summaries.* Units with more than 32 molecules divided into $\lceil n/32 \rceil$ linear fine summaries (33,033,351 in total); bit frequencies discarded below 0.05 and quantized with three bits (square-root spacing); scoring with $\lambda_0 = 2$ and $\lambda_1 = 0.75$.

- *Sizes.* Compressed payload of 48.4 GB, routing summaries of 14.1 GB, and directory of 0.2 GB for the fine-router layout. The raw packed fingerprints occupy 256 GB (about 238 GiB). Deployed capacity varies with the routing representation and payload layout.

- *Smaller libraries.* Nested uniform subsets of the billion-molecule sample. Table S7 gives the archived counts and payload digests for all four sizes.

Table S7: Frozen Enamine REAL Libraries Used with the Common Query Panel

| Molecules | Fine clusters | Units | Lists | Fine summaries | Scan CRC64NVME[a] |
| ---: | ---: | ---: | ---: | ---: | :--- |
| 1,000,000 | 128,900 | 128,900 | 1,000 | 137,010 | `xPNBC1i98VM=` |
| 10,000,000 | 313,624 | 313,624 | 3,163 | 536,251 | `bf0uc3LusqU=` |
| 100,000,000 | 1,468,746 | 1,468,746 | 10,000 | 4,021,838 | `3a7oskLnP5Y=` |
| 1,000,000,000 | 3,550,989 | 3,551,104 | 31,623 | 33,033,351 | `LioSgX75/DU=` |

[a]Base64 encoding of the checksum for the archived compressed exhaustive payload. The archive inventory was verified on October 26, 2026. The smaller rows use the historical 1024 KiB Zstandard scan layouts. The billion-row payload is from the November 5, 2026 scaling archive. Fine counts are for the BitBIRCH-Lean clustering and S3 construction described above.

#### S5.2 Verifications

- *Clustering.* All the $10^9$ molecules were assigned to exactly one cluster.

- *Coarsening.* Every identifier appears in exactly one list, and all the list populations are within the prescribed limits.

- *Contiguous payload.* Every write was read back and compared with the source; every identifier appears once, in the list indicated by its label; 63,246 additional records were independently compared with the input files.

- *Search layouts.* The populations of all the lists and a checksum of the identifiers are verified at the end of the conversion. The one-million gate described in Section S4 compares the streamed and in-memory builders.

- *Searches.* The exhaustive controls reproduced the identifiers and similarities of an independent exact scan of the original fingerprints. For every routed query, the recall calculated from the returned molecules was compared with the one obtained from the lists that contain the exact neighbors. The ties are broken by increasing identifier.

### S6 Returned Fingerprint Scores, Native Search, and Index Builds

#### S6.1 Similarity of Retrieved Neighbors

For binary fingerprints $x$ and $y$, we compute the exact Tanimoto similarity $T(x, y) = |x \cap y|/(|x| + |y| - |x \cap y|)$, where $|x|$ counts the set bits. For each query and returned rank $r$, we subtract the routed search's score at rank $r$ from the exhaustive score at the same rank. We average these rank-wise gaps over the first $k$ ranks and then over queries. A zero score gap can occur when the two identifiers differ but their fingerprints have the same similarity to the query.

At the six routers' own 95% recall@1000 settings for one billion molecules, mean rank-wise score loss was 0.00154–0.00170 Tanimoto units (Figure S7). These values come from exact scoring within the selected lists. The paired S3 top-1 and top-10 runs separately recorded the actual returned IDs and scores. At the 1B top-1 settings, best-hit loss averaged 0.00120–0.00253 depending on the router, with a maximum individual loss of 0.0816 (Figure S8).

#### S6.2 Native Search on Local NVMe

The native BBLean IVF benchmark used AWS `i4i.4xlarge` workers and local NVMe with the frozen list memberships, a compact payload, and the same 100 queries and exact references. The warm payload residency gate was 99%. Table S8 gives the full routed latency, including native list ranking, retrieval, and scoring. Figure S9 uses the measured probe grid and the local warm exact scan at each scale. We report medians for this native benchmark and means for the S3 timings.

The storage comparison (Figure S10) uses identical preselected Coarse-64 lists at 109 lists and at that router's observed-95% point. It measures payload handling and exact scoring using preselected lists. We verified cold residency at or below 1%, warm payload residency

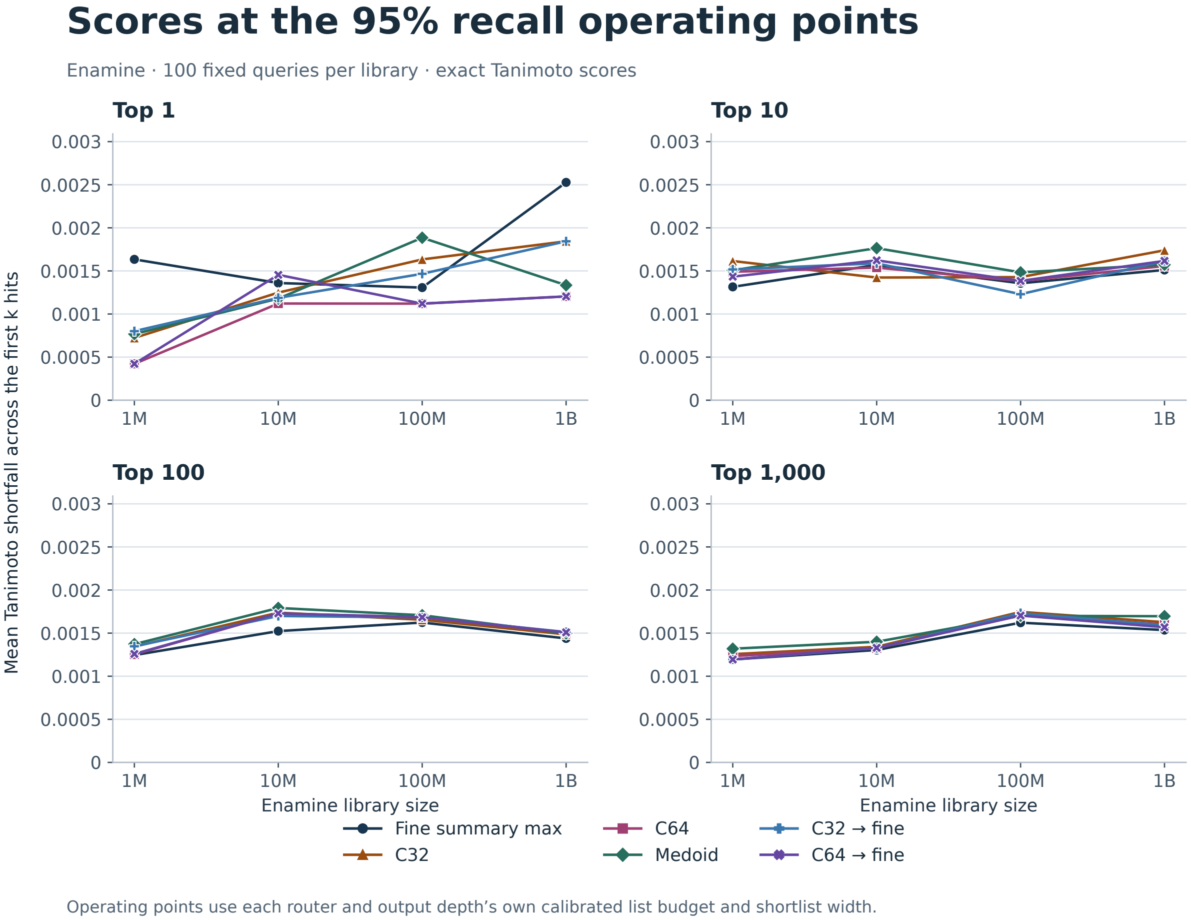


Figure S7: Rank-matched exact Tanimoto score loss at the router-specific 95% recall points, for the four Enamine libraries and depths 1, 10, 100, and 1000. Each query is compared to its exhaustive reference at the same ranks.

Table S8: Native Compact NVMe Top-10 Search at Observed 95% Recall

| Molecules | Medoid | Coarse-32 | Coarse-64 | Exact scan |
| --- | ---: | ---: | ---: | ---: |
| 1 million | 567/0.0369 | 362/0.0231 | 288/0.0185 | 0.0619 |
| 10 million | 1209/0.242 | 829/0.173 | 859/0.187 | 0.607 |
| 100 million | 2716/1.800 | 1260/0.807 | 1320/0.839 | 5.999 |
| 1 billion | 4245/7.547 | 1282/2.421 | 1356/2.463 | 52.517 |

Routed entries give opened lists followed by median wall time in seconds. Each cell has two executions per query. The exact controls scan the full warm compact payload and recover 100% of the reference neighbors.

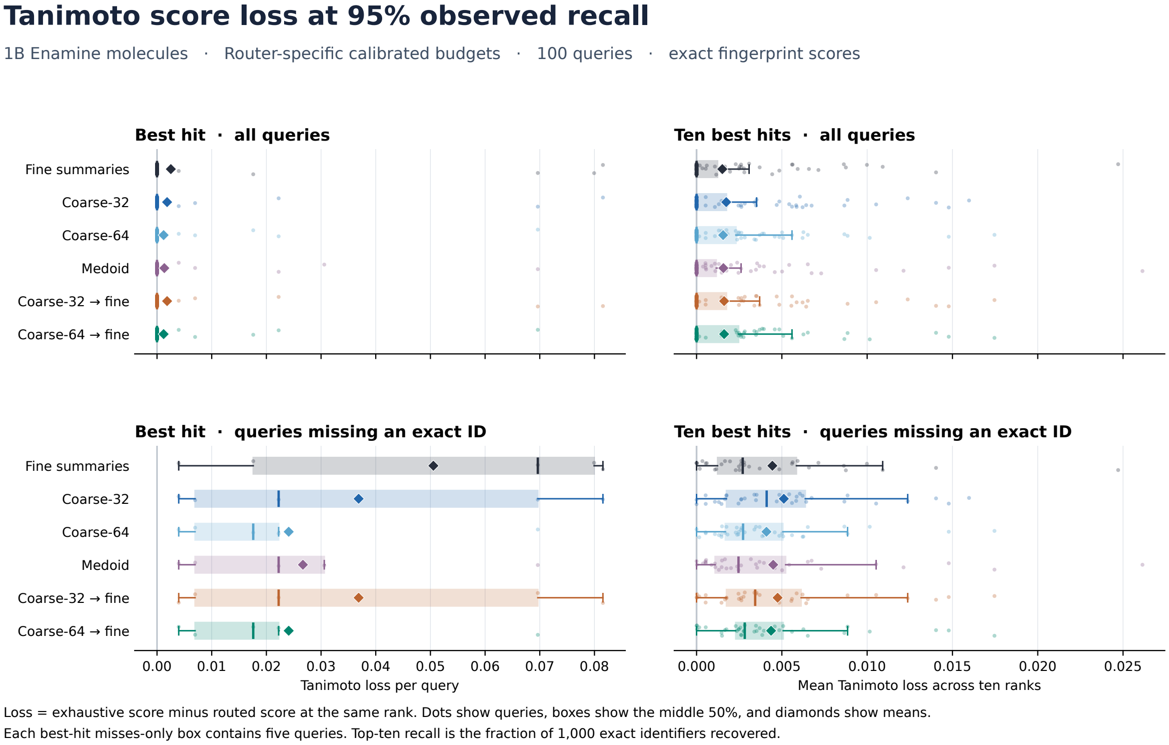


Figure S8: Per-query Tanimoto score gaps from the paired billion-molecule S3 top-1 and top-10 searches at observed 95% recall. For top-10, each gap is the mean difference over ten ranks within the query. The two timing repetitions had identical answers, so each query contributes once.

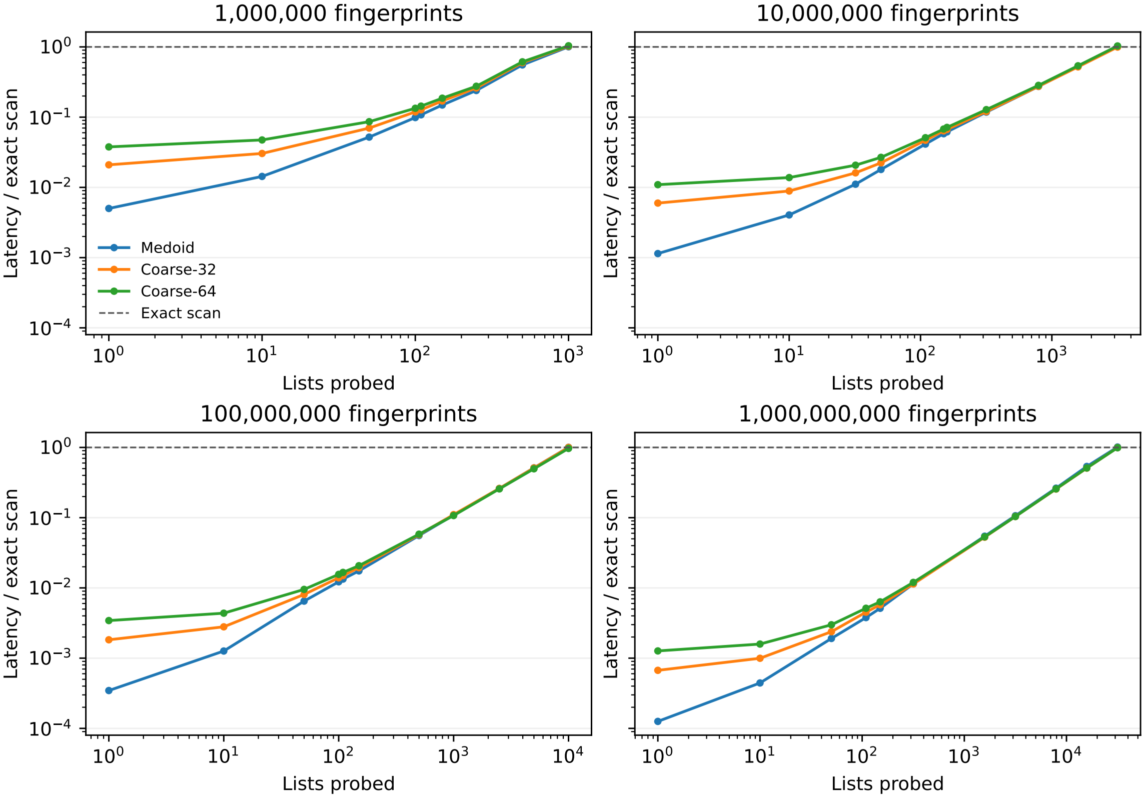


Figure S9: Complete native compact search latency relative to the warm exact scan at each probe budget. The figures include the measured all-list routed points to show where routing overhead can outweigh selective scoring.

at or above 99%, and warm-touched residency at or above 99% before each packed 1B query. At the 1B 1,356-list point, packed, compact, and archived Zstandard medians were 12.87, 5.30, and 7.28 s when cold, and 2.00, 2.41, and 6.43 s with the corresponding warm conditions. The 1B packed payload exceeds host RAM. Its warm-touched measurement checks only the selected pages, with 12.38 s median cache conditioning outside the p=1,356 query clock. Three completed packed cells were preserved from a first host and the remaining cells measured on a second same-type host in the same Availability Zone. Eighteen repeated bridge trials reproduced the ordered lists, candidate counts, IDs, and scores, with per-cell median latency ratios of 0.996–1.013.

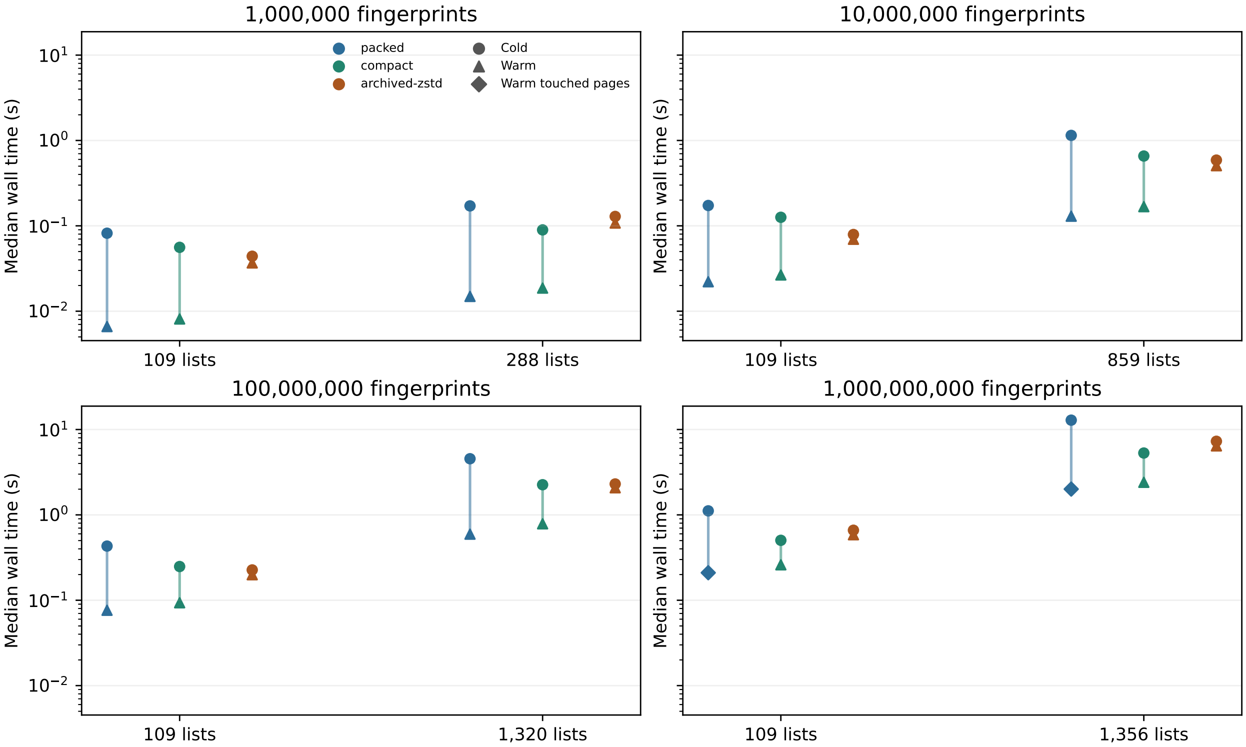


Figure S10: Local NVMe payload-format comparison on identical selected lists. The packed billion-molecule warm marker refers to query-touched pages. Cache conditioning is measured separately from median query latency.

#### S6.3 Construction with Shared Fine Memberships

The build comparisons start from the existing BitBIRCH fine memberships, after fingerprint generation and the initial clustering. The frozen research replay, native `IVFIndex` builder, and persistent `SearchIndex` build have separate clock boundaries (Table S9). Native uses BBLean at `c5225e63` and the persistent build uses `8f81501c`. The persistent 1B package was reopened with checksums and reproduced the exact top ten for the three independent reference queries. At 1B, the deployed native compact and persistent indexes occupied 66.33 and 62.01 GB, respectively.

Table S9: Construction and Reopen Times Using the Archived Fine Memberships (s)

| | Frozen research | | Native IVF | | Persistent API | |
| --- | --- | --- | --- | --- | --- | --- |
| Molecules | Coarsen | Post-pack | Centroids | Build | Build | Reopen |
| 1 million | 5.55 | 7.88 | 1.34 | 3.58 | 120.50 | 0.87 |
| 10 million | 29.09 | 49.35 | 8.33 | 20.89 | 820.66 | 4.57 |
| 100 million | 397.71 | 562.42 | 130.51 | 201.01 | 10,919.33 | 46.14 |
| 1 billion | 2957.83 | 1235.68[a] | 1183.33 | 1917.62 | 92,697.32 | 531.02 |

[a]Two checkpointed historical jobs at 1B. Coarsening is a fresh replay against the archived labels. Native IVF times separate centroid preparation from the builder and exclude reopen. The persistent API build includes the first open. The separate reopen verifies checksums and independent answers.

At 100 million molecules, paired native builds used the same fine input and Coarse-64 routing. The weighted normalized $k$-means builder took 22,973 s versus 201 s for greedy after centroid preparation. At 109 lists, the two recovered 83.8% and 82.6% of the exact top-ten identifiers, respectively, scoring about 1.21% of the library. At 1B, the full weighted fit requires at least 123.64 GB for its dense working arrays, above the 112 GiB worker limit. A pilot completed one Lloyd iteration with 65,536 sampled fine units and all 31,623 centers in 1271 s.

#### S6.4 Additional S3 Comparisons

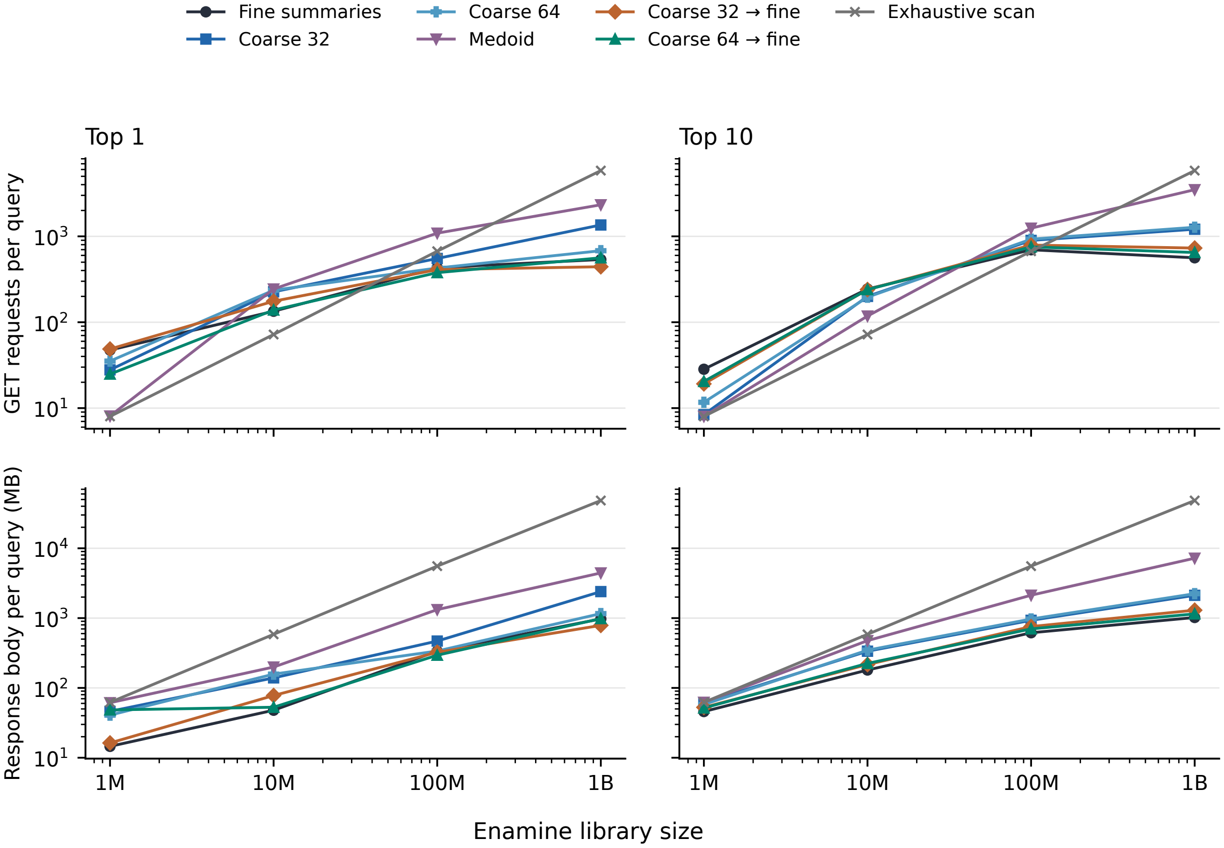


Figure S11: Mean GET attempts and response-body megabytes per query across library sizes for the observed-95% S3 settings and the exhaustive scans. In particular, at one million molecules the selected ranges may use more GETs than the scan while transferring fewer bytes.

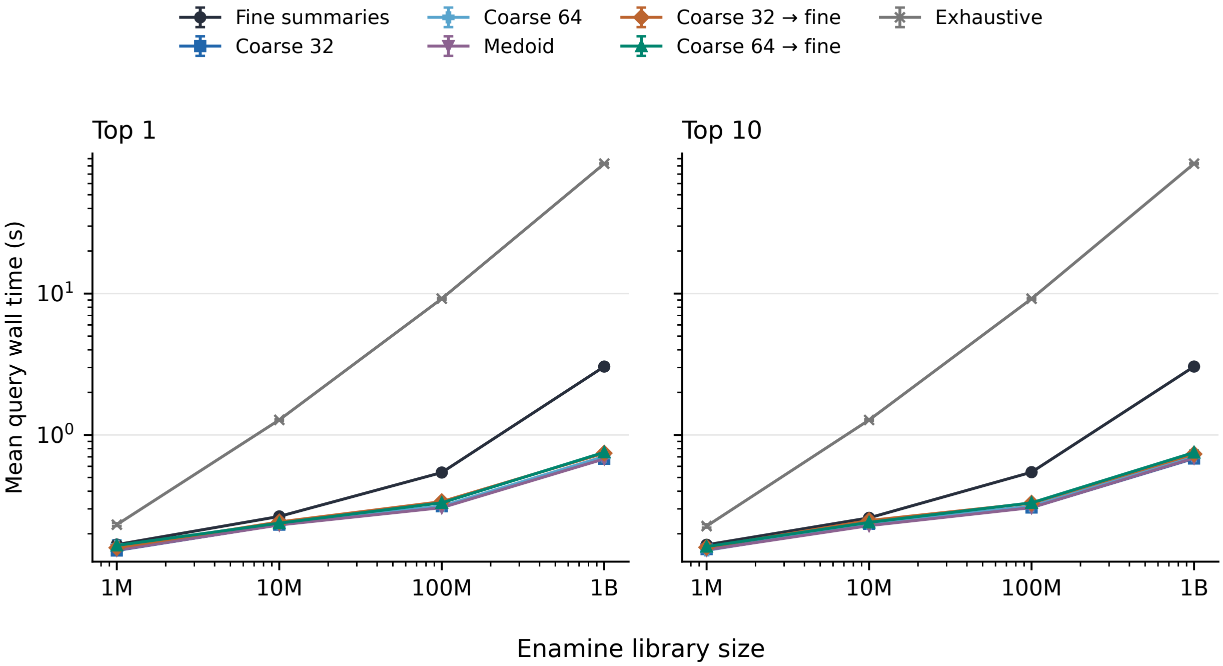


Figure S12: Measured S3 mean query wall time at 109 opened lists and for the exhaustive scan. The identical list budget allows routing and payload comparisons at the achieved recalls, which differ by router and scale.

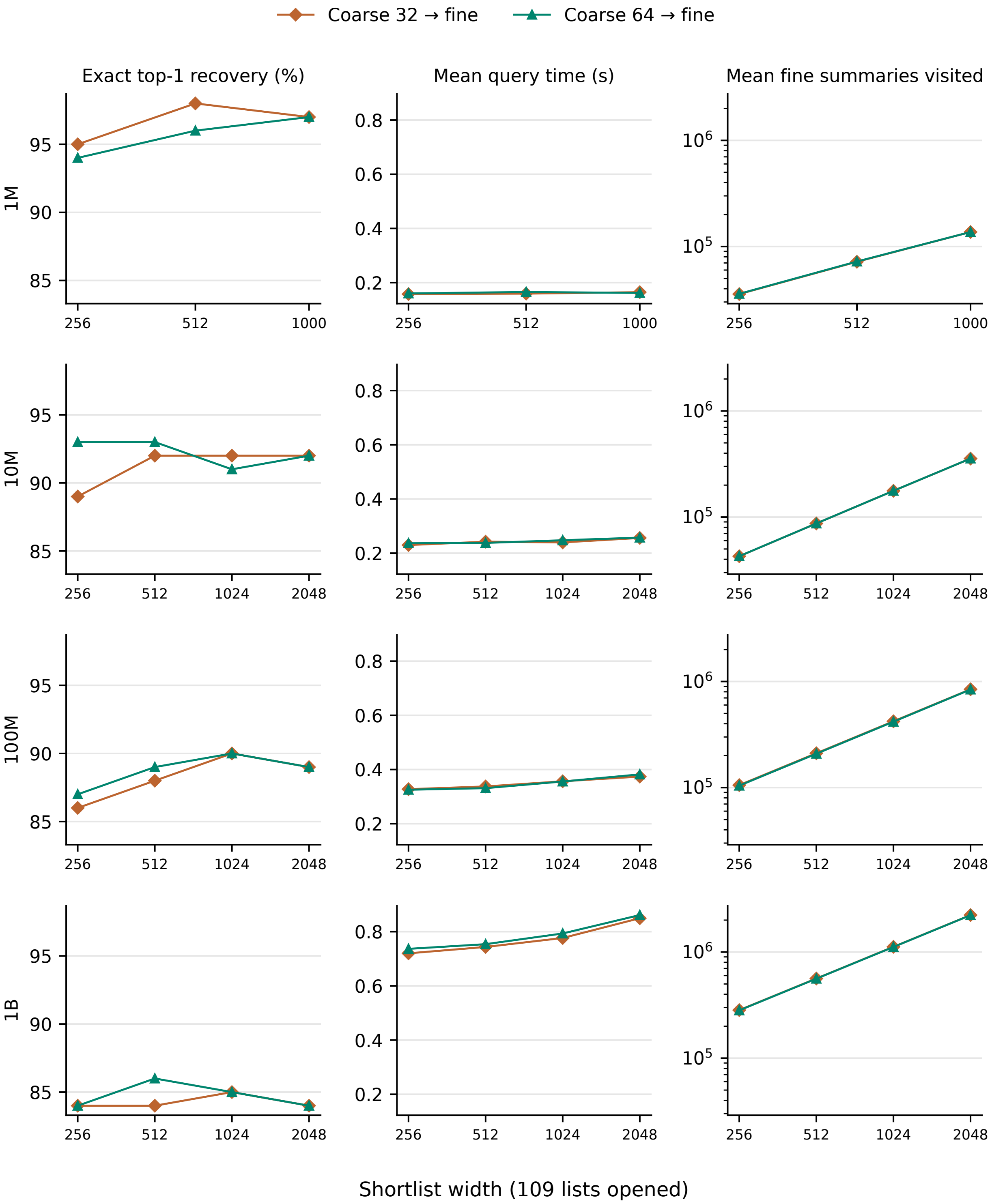


Figure S13: Measured shortlist-width sensitivity of coarse-to-fine S3 routing. The shortlist width varies at a common 109 opened lists, separating the work of reranking the shortlist from the number of payload lists opened.

### S7 Index Construction, Routing, and Command Reference

#### S7.1 Algorithms

Algorithms S1–S3 give the procedures for building lists, ranking and scoring them, and selecting a probe budget. Equation numbers in this section refer to the main text.

**Algorithm S1** From BitBIRCH clusters to search lists

**Ingredients:** packed fingerprints $\{\mathbf{x}\}$ ($N$ molecules); fine clusters with their centroids; number of lists $L$ (default $\lceil\sqrt{N}\,\rceil$)

**Result:** $L$ lists, each a union of units, with populations in $[P_{\min}, P_{\max}]$

$U, P_{\min}, P_{\max} \leftarrow$ eq 8
**for all** clusters $C$ **do** $\triangleright$ *Step 1*
    **if** $|C| \leq U$ **then** add $C$ to the units, with its BitBIRCH centroid
    **else** add the pieces of $\text{BISECT}(C)$ to the units, each with a new centroid
sort the units by decreasing population
$\mathcal{S} \leftarrow$ farthest-first selection of $L$ seeds among the $4L$ largest units, eq 9 $\triangleright$ *Step 2*
open one list per seed, with center $\mathbf{c}_s$ and load $\ell_j = n_s$
**for all** remaining units $u$, largest first **do** $\triangleright$ *Step 3*
    $F \leftarrow \{\, j : \text{eq 10 holds} \,\}$
    **if** $F \neq \emptyset$ **then** assign $u$ to $\arg\max_{j \in F} T(\mathbf{c}_u, \mathbf{c}_{s_j})$
    **else** spread $u$ over the lists, by decreasing $T(\mathbf{c}_u, \mathbf{c}_{s_j})$, as far as each can take
check that every molecule is in exactly one list, and every load in $[P_{\min}, P_{\max}]$ $\triangleright$ *Step 4*

**function** $\text{BISECT}(C)$ $\triangleright$ *split until no piece exceeds* $U$
    $r \leftarrow \lceil |C|/U \rceil$; **if** $r = 1$ **return** $\{C\}$
    $\bar{\mathbf{c}} \leftarrow$ centroid of $\leq 128$ evenly spaced members (the sample)
    $\mathbf{a} \leftarrow \arg\min_{\text{sample}} T(\mathbf{x}, \bar{\mathbf{c}})$; $\mathbf{b} \leftarrow \arg\min_{\text{sample}} T(\mathbf{x}, \mathbf{a})$ $\triangleright$ *the two “poles”*
    sort $C$ by decreasing $T(\mathbf{x}, \mathbf{a}) - T(\mathbf{x}, \mathbf{b})$; cut after the first $\lfloor |C| \lfloor r/2 \rfloor / r \rfloor$
    **return** $\text{BISECT}(\text{first part}) \cup \text{BISECT}(\text{second part})$

**Algorithm S2** Summaries, routing, and exact scoring of a query

**Ingredients:** lists from Algorithm S1; router (medoid, sublinear coarse with $M$, or linear fine with $m$); query $\mathbf{q}$ with *on* bits $Q$; $k$; $p$; optional threshold $\tau$

**Result:** the $k$ most similar molecules among the members of $p$ lists, with exact $T$

*At build time*
**for all** lists $j$ **do**
  **if** medoid **then** $\mathbf{m}_j \leftarrow$ eq 4
  **else if** sublinear coarse **then** $\text{S\small{UMMARIZE}}$(list $j$, $\min(n_j, M)$)
  **else for all** units $v$ in list $j$: $\text{S\small{UMMARIZE}}$(unit $v$, $\lceil n_v/m \rceil$)
**function** $\text{S\small{UMMARIZE}}$($Y$, $s$)
  sample $\leftarrow$ (up to) $64s$ evenly spaced members of $Y$; $\mathbf{z}_1 \leftarrow$ first member of $Y$
  **for** $t = 2, \ldots, s$: $\mathbf{z}_t \leftarrow \arg\min_{\mathbf{y} \in \text{sample}} \max_{t' < t} T(\mathbf{y}, \mathbf{z}_{t'})$ ▷ *farthest first*
  **repeat twice:** assign every $\mathbf{y} \in Y$ to $\arg\max_t T(\mathbf{y}, \mathbf{z}_t)$; $\mathbf{z}_t \leftarrow$ centroid of its members
  **for all** non-empty groups $u$: store $n_u$, $\bar{p}_u$, and $\hat{f}_{ub} = \text{round}(255\, k_{ub}/n_u)$

*At query time*
$\sigma_j \leftarrow T(\mathbf{q}, \mathbf{m}_j)$ (medoid), or $\max_{u \in j} s_u$ with eqs 11 and 12 (summaries)
$J_p \leftarrow$ indices of the $p$ largest $\sigma_j$ ▷ *routing ends here*
**for all** members $\mathbf{x}$ of the lists in $J_p$ **do**
  $T(\mathbf{q}, \mathbf{x}) = a/(c_{\mathbf{x}} + |Q| - a)$, with $a$ from eq 14 or a packed popcount
discard the members with $T < \tau$; **return** the top $k$, by decreasing $T$ (index, $T$, SMILES)

**Algorithm S3** Calibrating the number of lists to open

**Ingredients:** an index with $L$ lists; a panel of queries; $k$; a target recall $R^*$ (e.g., 0.95)

**Result:** the smallest $p$ that reaches $R^*$, and the fraction of the library it scores

**for all** queries $x$ in the panel **do**
  $G_k(x) \leftarrow$ search with $p = L$ ▷ *every list opened: exact*
  $\sigma(x) \leftarrow$ list scores; rank $\rho(y)$ of the list of every $y \in G_k(x)$ ▷ *one routing call*
**for all** integer prefixes $p = 1, \ldots, L$ **do**
  $\overline{\text{recall}}(p) \leftarrow$ mean over $x$ of $|\{y \in G_k(x) : \rho(y) \leq p\}|/k$ ▷ *eq 5, no rescoring*
$p^* \leftarrow \min\{p : \overline{\text{recall}}(p) \geq R^*\}$
**return** $p^*$ and the mean fraction of molecules in the first $p^*$ lists

#### S7.2 Billion-Molecule Build Record

Table S10 summarizes the construction stages and deployed size of the fine-router index.

Table S10: Construction of the Billion-Molecule Index with the Fine Router[a]

| stage | output | time or size |
| --- | --- | --- |
| fingerprints | $10^9$ molecules sampled across the 97,764 shards of the archived REAL collection; 2048-bit ECFP4 | 238.4 GiB |
| fine clustering | 3,550,989 BitBIRCH clusters (median population of 86); one initial round, four merging rounds, and a final merge | 3 h 42 min |
| coarsening | 3,551,104 units assembled into 31,623 lists with 15,811–47,434 molecules | 64 min |
| index | Zstandard blocks with fingerprints, identifiers, and popcounts (48.4 GB); sparse summaries of 33,033,351 linear fine summaries (14.1 GB); directory (0.2 GB) | 58.42 GiB |
| storage | Amazon S3 Standard, one region, no resident copy | $1.34 per month |

[a] All the stages ran on one r7i.4xlarge instance (16 vCPUs, 128 GiB). The clustering time includes the merging rounds and the validation of the memberships; the generation of the fingerprints is not included.

#### S7.3 Running the Native IVF Commands

The native IVF pipeline used in the single-thread benchmarks is available in bblean.[S15] The commands below refer to `bblean.ivf` at the tested revision `e566615`. To install that revision, use `python -m pip install` with the source requirement `git+https://github.com/mqcomplab/bblean.git@e566615381207b450981c02a1dfe6df1bf447353`. The persistent `SearchIndex` interface is a separate implementation.

1. `bb fps-from-smiles` converts a SMILES file into packed fingerprints (2048-bit ECFP4 by default). The position of each molecule in this array becomes its index in all the subsequent steps.

2. `bb run` (serial) or `bb multiround` (parallel) clusters the fingerprints with BitBIRCH-Lean. The similarity threshold is the key parameter here (0.30 for ECFP4, while `bb thresh` provides an estimate for other representations[S16]). We strongly recommend checking the cluster populations (e.g., with `bb plot-pops`) before continuing, since a poorly chosen threshold can place a whole library in a handful of clusters.

3. `bb build-idx` turns the clustering into an index, performing Algorithm S1 and the build-time part of Algorithm S2. The fingerprints are memory-mapped and processed one list at a time, so they never have to be held in memory at once. The options of this command that have the largest effect on the index are collected in Table S11. (Alternatively, both clustering commands accept the `--build-idx` option, which builds the index with the default options in the same run.)

4. `bb query-idx` returns the $k$ nearest neighbors of one or more query SMILES among the members of the $p$ top-ranked lists. From Python, the same search is just a call to `IVFIndex.search`.

Table S11: Options of the Indexing Commands That Most Affect the Result[a]

| option | default | meaning |
|---|---|---|
| *building the index* (`bb build-idx`) | | |
| `--n-clusters` | $\lceil \sqrt{N} \rceil$ | number of lists, $L$ (eq 7) |
| `--method` | `greedy-heuristic` | coarsening; also `kmeans` (and its `-weighted` and `-normalized` variants) and `agglomerative`, which do not bound the populations |
| `--split-large-clusters` | on | bisect the clusters with more than $\lceil N/L \rceil$ molecules (Section 2.3 of the main text) |
| `--fine-cluster-centrals` | `centroid` | representatives of the units for the coarsening; `medoid` is costlier, for small gains |
| `--search-routing-method` | `sublinear` | `medoid`, `sublinear` ($M = 64$), or `linear` ($m = 32$); other sizes as `sublinear-coarse-`$M$ or `linear-fine-`$m$`fp` |
| `--compact-index` | on | gap encoding of eq 13, $\sim$4 times smaller, 15–20% slower to score |
| `-s`, `--smiles` | from the clustering | SMILES returned with the results |
| *querying the index* (`bb query-idx`) | | |
| `-k` | 10 | number of neighbors, $k$ |
| `-p`, `--probe` | 1 | number of lists opened, $p$; calibrate it (Algorithm S3) |
| `-t`, `--threshold` | 0 | discard the candidates with $T < \tau$ |
| `-f`, `-n` | `ecfp4`, 2048 | fingerprint kind and size of the queries; must match the index |

[a] Both commands accept `--help` for the complete list. The routing multipliers $\lambda_0$ and $\lambda_1$ of eq 12 can be changed when the index is opened from Python.

### S8 Projected Top-1 Search beyond One Billion Molecules

Table S12 extends the measured range using a single growing index. With $L$ balanced lists and $p$ lists opened, a query scores approximately $pN/L$ molecules. At $L \approx \sqrt{N}$, the work advantage over scanning $N$ molecules therefore grows as $\sqrt{N}/p$. The calculations use the measured coarse-32 two-stage search at one billion molecules as their baseline.

Table S12: Single-index scaling scenario for top-1 search with coarse-32 shortlisting and fine reranking. The 1B row uses measured work and times. Larger rows are conditional projections.

| Molecules | Recall@1 | Lists | Opened | Full index | Scan (min) | Routed (s) | Speedup (×) | USD/1,000 queries |
| --- | --- | ---: | ---: | ---: | ---: | ---: | ---: | ---: |
| 1B | 95/100 | 31,623 | 452 | 65.5 GB | 1.4 | 2.7 | 30.9 | 0.97 |
| 10B | 95% target | 100,000 | 782 | 640.3 GB | 13.8 | 14.7 | 56.5 | 5.29 |
| 100B | 95% target | 316,228 | 1,354 | 6.36 TB | 138.2 | 80.5 | 103.1 | 28.96 |
| 1T | 95% target | 1,000,000 | 2,344 | 63.44 TB | 1382.3 | 441.3 | 187.9 | 158.80 |

The number of lists is $\lceil\sqrt{N}\rceil$. Log–log fits to the four measured libraries give exponents of 0.238 for lists opened and 0.269 for shortlist width at 95% observed recall. Projections anchor these budgets at their 1B values of 452 and 1,582. Routed payload work scales with the number opened times the mean list population; fine reranking work scales with shortlist width times mean population. Coarse routing scales with list count and exhaustive search with molecule count. The model holds compression, summary density, processing throughput, mean bytes per GET and case-study unit prices fixed. Full index includes payload, directories, coarse routing data and fine sidecars. Search costs exclude initialization and additional memory or workers. The required budgets and achieved recall above 1B remain unmeasured.
